# Generative AI enables large-scale dataset construction for generalizable animal behavior analysis

**DOI:** 10.64898/2026.12.01.770592

**Authors:** Henry Oo, Jaden Harris, Sanjana Avileli, Ibrahim Khalid, Ava Gardner, Katie Lieu, Sabrina Lee, Siona Srivastava, Asher Stang, Zhelia Arif, Wissem Gmach, Alisha Pillai, Jie Yang, Reafa Hossain, Keegan F. Hoag, Elizabeth Ivanova, Wenhui Hu, Peter J. Hamilton, Herbert Zheng Wu, Audrey D. Lafrenaye, Can Tao, Guang-Wei Zhang

**Affiliations:** Department of Neuroscience and Anatomy, School of Medicine, Virginia Commonwealth University, Richmond, VA 23298, USA; Graduate Program in Neuroscience, School of Medicine, Virginia Commonwealth University, Richmond, VA 23298, USA; Nash Family Department of Neuroscience and Friedman Brain Institute, Icahn School of Medicine at Mount Sinai, New York, NY, USA; University of Southern California, Los Angeles, CA, USA

## Abstract

Computer vision has transformed animal behavior analysis, with tools enabling efficient learning from small labeled datasets. However, generalization across experimental conditions remains challenging. Large vision models demonstrate the importance of training data scale and diversity for generalization, yet animal datasets remain limited and challenging to scale through conventional approaches. Here we present AnimalWorld, a framework for scalable, species-specific dataset construction by repurposing the rich visual knowledge encoded in image and video generation models. AnimalWorld uses literature-informed prompts to guide data generation and supports human-in-the-loop annotation. Using mice as an example, we established MouseWorld, comprising 1.32 million frames spanning diverse experimental conditions. Vision models trained on MouseWorld demonstrated generalization across datasets, outperforming evaluated pretrained models in detection, tracking and pose estimation. Extension to Yucatan minipigs demonstrated cross-species applicability. AnimalWorld provides a scalable approach to constructing reusable datasets for developing generalizable vision models while reducing reliance on animal experimentation for data collection.

## Introduction

Computer vision and machine learning have enabled quantitative measurements of movement, posture and complex social interactions from videos of behaving animals^1–8^. Over the past decade, tools such as DeepLabCut^1,9^ and SLEAP^2^ have enabled efficient training of accurate pose-estimation models from small labeled datasets, substantially reducing the manual effort required to annotate experimental recordings and making automated behavioral analysis accessible across species and experimental designs for individual laboratories. However, recordings across laboratories can differ substantially in camera perspective, illumination, background and experimental apparatus^3,9,10^. Models trained on datasets collected within individual laboratories are often optimized for specific experimental conditions, animal strains and recording apparatus; differences between laboratories can therefore make it challenging to apply these models directly to new recordings^10–12^ **(Fig. S1)**.

In animal research, pooling heterogeneous pose datasets has been shown to support the development of pretrained models across species and improve data efficiency when adapting to new recordings^10^. More broadly, advances in computer vision have demonstrated that training large vision models on large-scale datasets^13^ can substantially improve performance and enable state-of-the-art results on visual recognition benchmarks^14,15^. However, constructing sufficiently diverse, species-specific animal behavior datasets remains challenging to scale through conventional data collection and annotation approaches, particularly for individual laboratories and less commonly studied animal models.

Recent advances in generative artificial intelligence (AI) offer an alternative approach to addressing this limitation. Large-scale image and video generation models acquire visual knowledge through training on broad collections of images and videos^16,17^. Diffusion-based models^16^ learn regularities in object appearance and scene structure^18^ by reconstructing visual content from noise, while text conditioning connects these representations to semantic descriptions. For animal research, this visual knowledge could be repurposed to construct species-specific training datasets^19,20^ by using text prompts^16,17^ and reference images^21,22^ to vary animal appearance, posture, group size and recording conditions. Generative editing^21,23^ can further expand this diversity by modifying animal appearance and recording environments; existing pose annotations can be reused when body geometry, keypoint locations and visibility are preserved. Together, these capabilities offer a way to extend training-data coverage beyond the recordings available to individual laboratories and support the development of animal vision models.

In this study, we present the AnimalWorld system, which uses generative AI for large-scale image and video generation to construct species-specific training datasets for generalizable animal behavior analysis **(Figs. 1 and S2)**. The system generates structured prompts from literature-derived taxonomies of species, behaviors and experimental conditions. These prompts guide image and video generation and augmentation at scale using large generative models, with optional reference images providing additional experimental context. Intermediate models then propose annotations, which undergo human-in-the-loop review and correction to establish annotated training datasets. These datasets are used to train detection and pose-estimation models, which are integrated with identity-preserving tracking for deployment on real animal recordings. Using mice as an example, we established MouseWorld, a training corpus comprising 1.32 million annotated frames spanning diverse experimental conditions. Vision models trained using MouseWorld demonstrated robust generalization across evaluated real-world datasets and laboratories, outperforming evaluated pretrained baselines and models trained on publicly available real-world datasets. We further extended the system to Yucatan minipigs, demonstrating its applicability across species. Together, the AnimalWorld system establishes a scalable approach to overcoming training-data limitations through generative AI, providing reusable datasets and deployable vision models for generalizable animal behavior analysis while reducing animal use associated with dataset construction.

**Figure 1.**
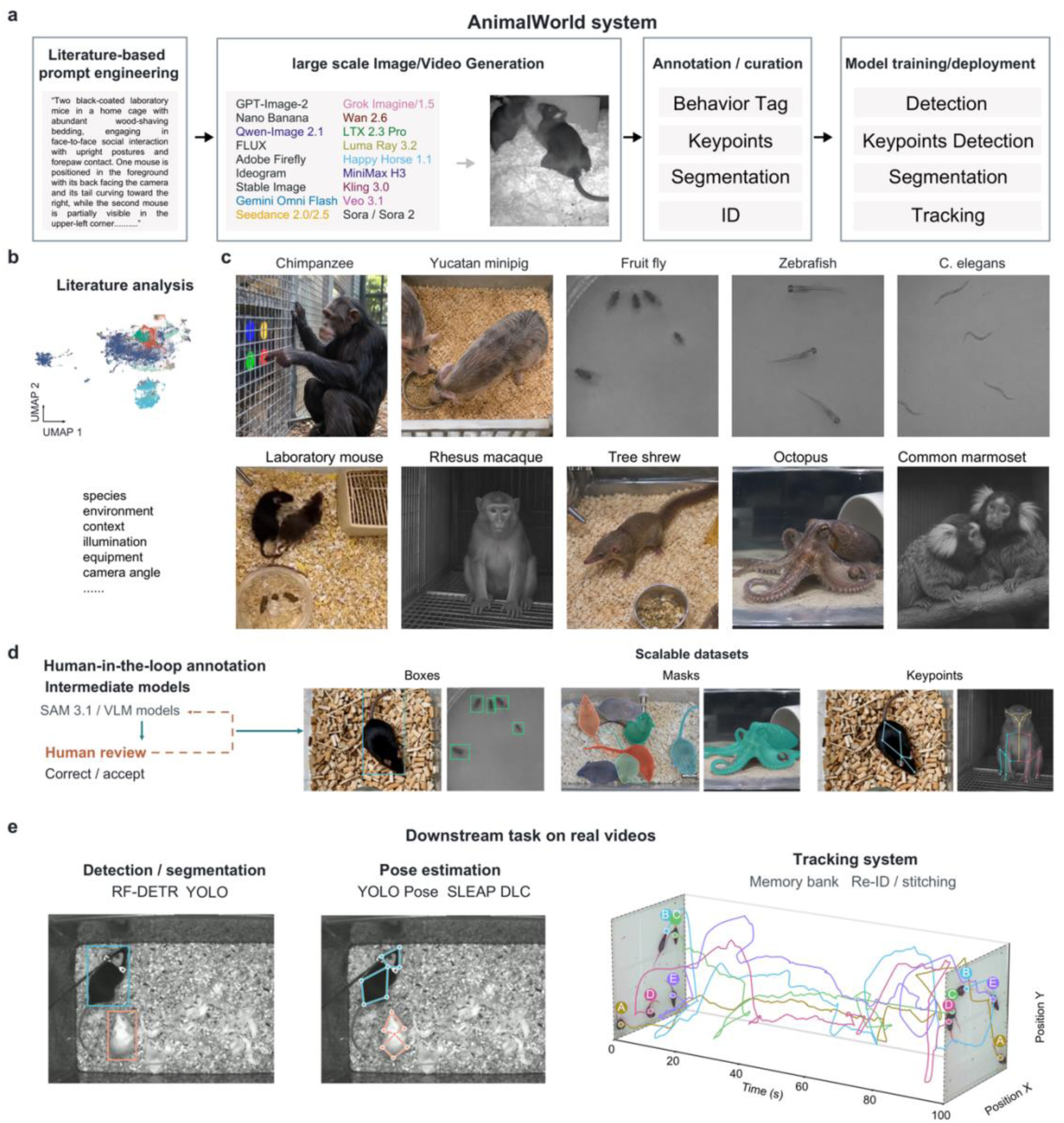
AnimalWorld system. **a**, Overview of the AnimalWorld system. Literature-guided prompts direct image and video generation, followed by annotation, curation and model training for detection, pose estimation, segmentation and tracking. **b,** Literature-derived descriptions of species, environment, experimental context, illumination, equipment and camera perspective guide prompt construction. **c,** Representative generated images spanning chimpanzees, Yucatan minipigs, fruit flies, zebrafish, *Caenorhabditis elegans*, laboratory mice, rhesus macaques, tree shrews, octopuses and common marmosets. **d,** Model-assisted human-in-the-loop annotation. Intermediate models propose annotations for human review and correction. Examples on generated images show bounding boxes, instance masks and anatomical keypoints across species; the dashed arrow indicates refinement following review. **e,** Downstream analysis of real recordings. Detection and segmentation options include RF-DETR and YOLO. Pose options include YOLO Pose, DeepLabCut (DLC) and SLEAP-compatible keypoint export. Detection and pose estimates are shown on the same CalMS21 frame. The tracking system combines memory, re-identification and trajectory stitching; the space–time visualization follows the five mouse identities.

## Results

### The AnimalWorld system

Starting from a target species, the AnimalWorld system extracts behavioral and experimental information from published literature and organizes it into structured taxonomies describing animal appearance, behavior, social configurations, recording environments, illumination, equipment and camera perspective. Combinations of these categories guide prompt construction for image and video generation **(Fig. 1a,b)**. The workflow supports both local open-weight models and commercial generation services through modular adapters.

To assess animal species coverage, we surveyed the literature and generated prompts covering commonly used animal models^24^. We found that generative models exhibited broad coverage of animal species, including mammals, birds, reptiles, amphibians, fishes and diverse invertebrate groups, illustrating the breadth of animal forms and experimental settings that can be represented through the workflow **(Figs. 1c and S2)**. This coverage provides a foundation for generating species-specific training datasets for a wider range of research communities.

After data generation, image and video content enters a model-assisted annotation workflow in which intermediate models, including vision-language models (VLMs) and Segment Anything Models (SAM)^25,26^, propose bounding boxes, instance masks, identity trajectories and anatomical keypoints. The system supports human-in-the-loop review for annotation correction, acceptance or rejection before annotations enter the training resource **(Fig. 1d)**. The resulting datasets support downstream tasks, including detection, segmentation and pose estimation. Supported workflows include detection and segmentation training with RF-DETR^27^ and YOLO^28^, pose-estimation training with YOLO Pose^28^, and annotation export for DeepLabCut^1^ and SLEAP^2^ workflows. Trained detection and pose models are integrated with identity-preserving tracking for application to real recordings **(Fig. 1e)**.

### MouseWorld: large-scale dataset construction for mice

To demonstrate the system, we established MouseWorld using mice as an example. Drawing on more than 47,000 scientific publications, we generated structured prompts covering diverse behavioral paradigms, animal appearances and experimental settings. Multiple generative image and video models produced scenes ranging from individual mice to groups engaged in social interactions, across home cages, open fields, mazes and other recording environments. The generated recordings also captured challenging visual conditions, including variable illumination, coat colors, occlusion, camera perspectives and experimental equipment **(Fig. 2a,b)**.

**Figure 2.**
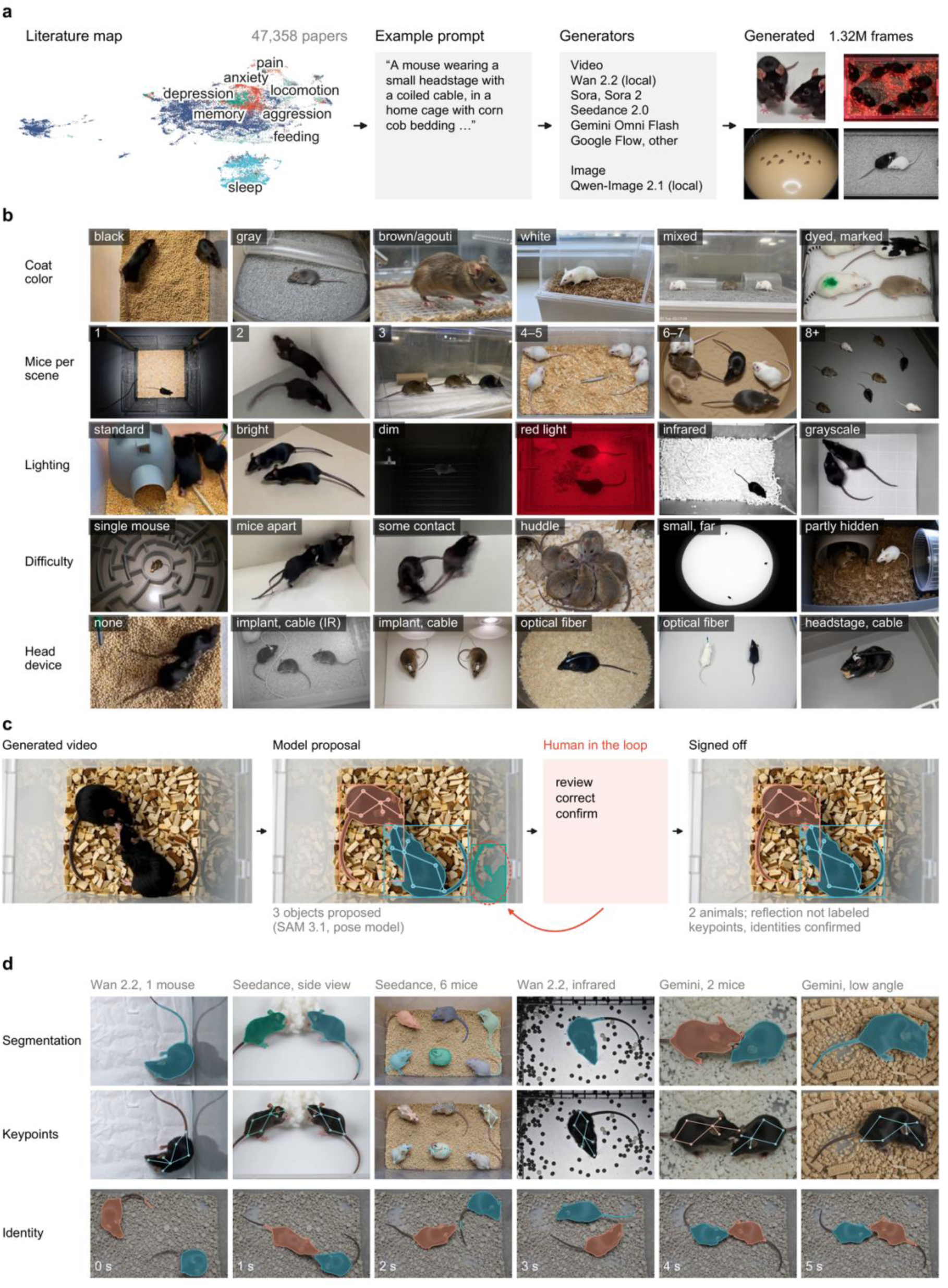
Large-scale MouseWorld construction. **a**, Mouse-specific literature map, prompts and generation models. Colors denote behavior categories. The MouseWorld resource contains approximately 1.32 million frames, including augmented and repeated entries. **b,** Examples grouped by coat color, mice per scene, lighting, visibility and head-mounted device. Infrared and grayscale refer to the appearance of the generated scene. **c,** Model-assisted human-in-the-loop annotation. Reviewers correct model proposals and remove false objects before accepting annotations and identities. **d,** Masks and keypoints for clips generated with Wan 2.2, Seedance or Gemini (upper rows). In the lower row, the same two colors follow individual mice at 1-s intervals from 0 to 5 s.

Through generation and augmentation, MouseWorld comprised approximately 1.32 million frames, incorporating additional variation in lighting, contrast, blur and image resolution **(Fig. 2a)**. Automated segmentation and quality control provided instance-level annotations across the dataset, while human-in-the-loop review established identity trajectories and anatomical keypoint labels for selected recordings **(Figs. 2c,d and S3)**. MouseWorld thus provides a large-scale training resource for developing and evaluating transferable animal vision models, including the detection, tracking and pose estimation models described below.

### Mouse detection across recording conditions

To evaluate whether generated training data could improve mouse detection and segmentation, we trained task-specific detectors using the MouseWorld dataset. For detection and segmentation, we trained MouseWorld-DET and MouseWorld-DET-Lite exclusively on generated MouseWorld images, using RF-DETR-Seg-L^27^ and the lighter YOLO11s-seg^28^ architectures, respectively **(Fig. 3a)**. We benchmarked both models against released pretrained and foundation-model configurations using held-out images from ten recording groups. MouseWorld-DET achieved the highest overall detection recall of 90%, with 4.2 false detections per 100 mice, outperforming the evaluated DeepLabCut SuperAnimal^10^, OWLv2^29^ and SAM 3.1^26^. The closest comparison model, SAM 3.1, detected 81% of mice with 17 false detections per 100, whereas MouseWorld-DET-Lite achieved 87% recall with 5.7 false detections **(Fig. 3b)**. MouseWorld-DET maintained strong performance across recording sources, achieving the highest recall in seven of the ten groups, although certain infrared recordings remained challenging **(Fig. 3c)**. Threshold analyses are presented **(Fig. S5)**.

**Figure 3.**
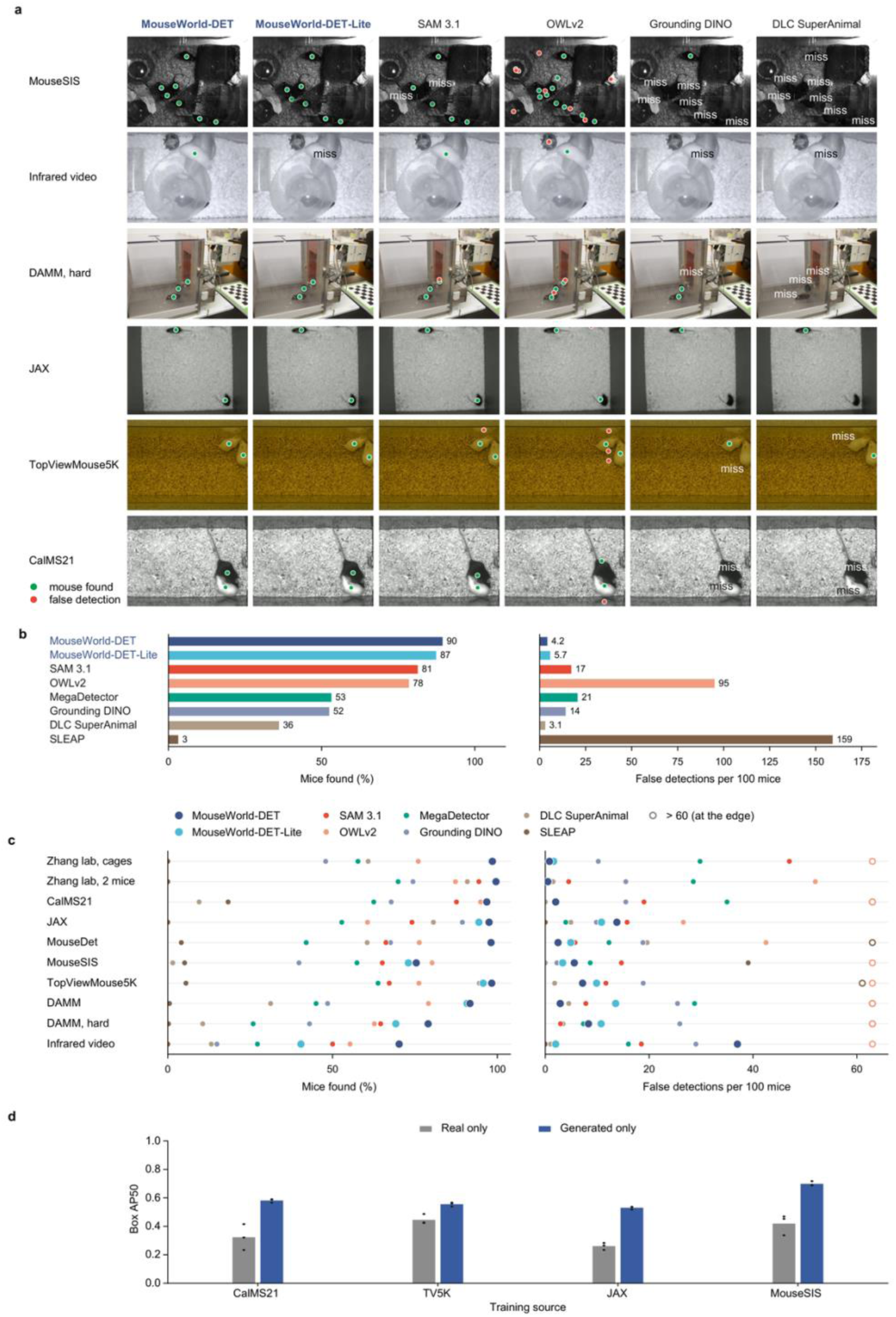
Mouse detection across recording conditions. **a**, Detection examples from six test groups (rows) for the models shown (columns). Green points identify matched reference mice and red points mark unmatched detections. **b,** Pooled recall and false detections per 100 reference mice across 3,063 held-out images (8,022 mouse instances, ten groups). Images were drawn from held-out recordings or official test splits and were independent of task-specific training, checkpoint selection and threshold selection (Methods). Mask centroids, box centers or mean keypoint positions were matched one-to-one to reference boxes. A point had to fall inside a box, with matches ordered by distance to its center. Unmatched points counted as false detections. Comparators include SAM 3.1, OWLv2, MegaDetector, Grounding DINO, DeepLabCut SuperAnimal and SLEAP. **c,** Recall and false detections by recording group. Each point is one model in one group. Larger blue and cyan points denote MouseWorld-DET and MouseWorld-DET-Lite. Open circles at the right edge indicate more than 60 false detections per 100 mice. **d,** Matched-budget detection comparison using YOLO segmentation models trained on real data or generated MouseWorld data.

To examine the contribution of generated training data, we performed controlled comparisons using matched YOLO architectures and training budgets. Models trained on the generated MouseWorld subset alone achieved higher mean transfer box AP50 than models trained on individual real datasets **(Fig. 3d)**. Adding an individual real training source to the generated data further improved mean transfer box AP50 on the other recording sources **(Fig. S4a)**.

### Pose estimation across recording sources

We next evaluated whether generated training data could support pose estimation across recording conditions by training MouseWorld-Pose exclusively on crops from generated MouseWorld images. MouseWorld-Pose estimates anatomical keypoints independently for each detected animal, using standardized image crops to accommodate differences in animal size, camera perspective and recording resolution **(Fig. 4a,b)**.

**Figure 4.**
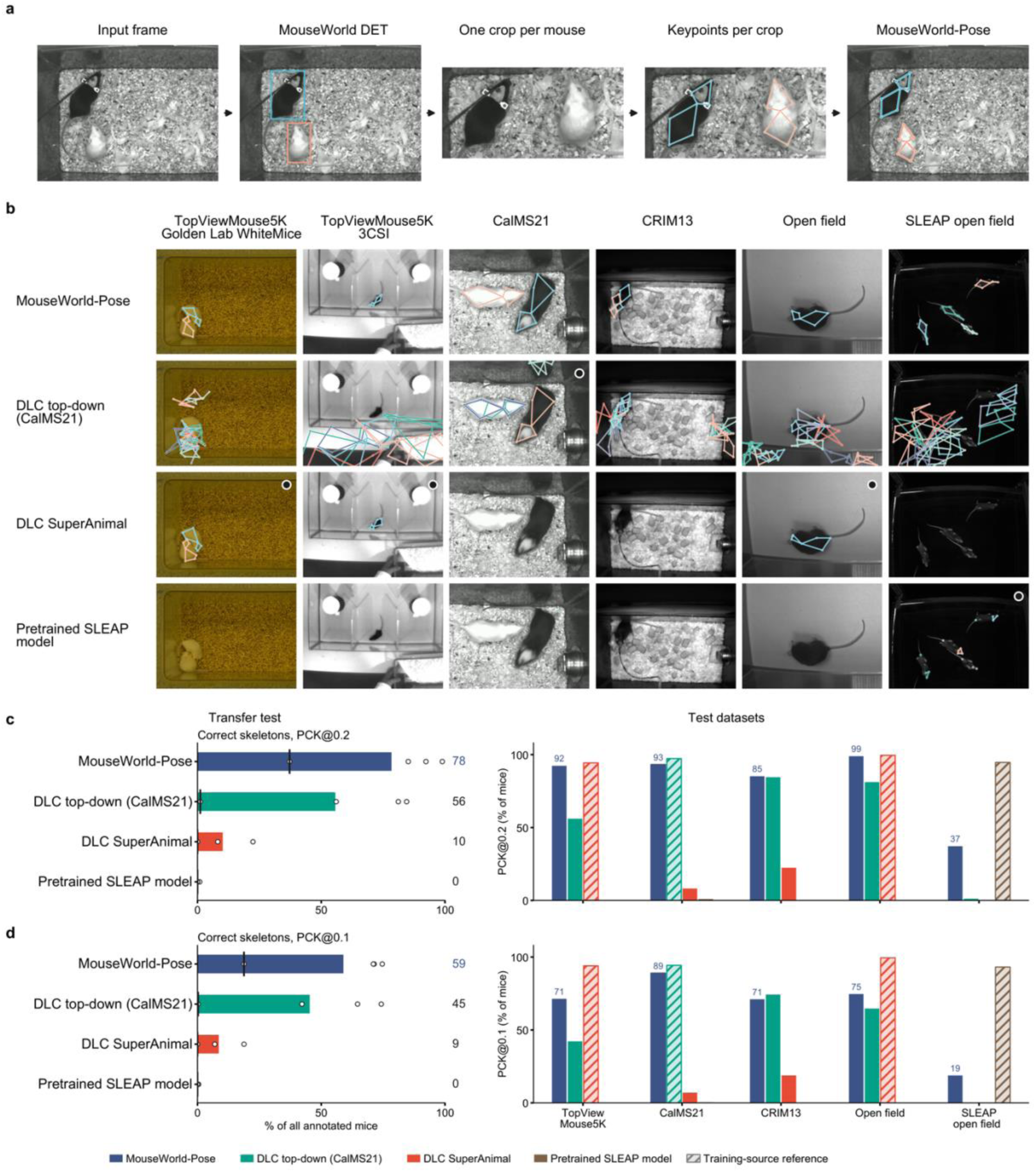
Generalizable pose estimation. **a**, MouseWorld-DET locates each mouse. MouseWorld-Pose predicts keypoints in each crop and returns them to the original frame. Colors distinguish the two mice. **b,** Pose predictions by model (rows) on two TopViewMouse5K examples (Golden Lab WhiteMice and 3CSI), CalMS21, CRIM13, an open-field recording and the SLEAP open-field example (columns). Open circles identify training-source reference examples for the comparison models. **c,d,** Correct-skeleton yield at PCK@0.2 (c) and PCK@0.1 (d), expressed as the percentage of all annotated mice that were detected and had every scored landmark within 0.2 or 0.1 reference body lengths, respectively. Missed mice were counted as incorrect. Left, bars give the reported cross-dataset mean, points give the individual group yields included in that mean and ticks mark the lowest yield. The MouseWorld-Pose mean uses TopViewMouse5K-A, CRIM13, DeepLabCut open field and SLEAP open field; its CalMS21-B result is shown separately on the right and is not included in the mean. Right, hatching marks comparator training-source references excluded from the mean: CalMS21 for top-down DeepLabCut, TopViewMouse5K and Open field for SuperAnimal, and SLEAP open field for pretrained SLEAP. The respective comparator means use four, three and four groups. Final evaluation recordings were held out from model development and selection (Methods). CalMS21-B keypoint references in the supplementary evaluation are MARS pose-estimator outputs; detection-conditioned landmark accuracy is reported separately **(Fig. S6)**.

To evaluate cross-dataset transfer, we assessed pose estimation performance across datasets spanning diverse laboratories and experimental conditions. MouseWorld-Pose achieved a mean correct-skeleton yield of 78% across four test groups at PCK@0.2, compared with 56% for a CalMS21^30^-trained DeepLabCut^1^ model, 10% for the evaluated DeepLabCut SuperAnimal^10^ checkpoint and 0% for the evaluated pretrained SLEAP^2^ checkpoint **(Fig. 4c)**. CalMS21 results for MouseWorld-Pose are shown separately. Comparator summaries excluded their training-source groups, so the included groups differed among models. MouseWorld-Pose achieved a mean yield of 59% at the more stringent PCK@0.1 threshold **(Fig. 4d)**. Performance varied across datasets, with correct-skeleton yields exceeding 85% in several recording sources. Landmark accuracy among detected, matched mice is reported separately **(Fig. S6)**.

To isolate the contribution of generated data to pose estimation, we compared training-data conditions using matched model architectures, initialization, detector boxes and update budgets. On the held-out TopViewMouse5K-A^10^ subset, a resource spanning ten laboratories, models trained on generated data achieved 90% correct-skeleton yield at PCK@0.2, compared with 76% for models trained on real CalMS21 recordings with conventional augmentation and 41% without augmentation. Adding real training data increased yield from 90% to 91% on this dataset **(Fig. S4b)**. The controlled comparisons further indicate that the improvement extends beyond conventional data augmentation, supporting the value of generated training examples for developing transferable animal pose estimation models.

### Identity tracking in multi-animal recordings

We then tested whether a detector trained on MouseWorld could support identity-preserving analysis of multi-animal recordings when integrated with a tracking system. We designed MouseWorld-Track as a framework that integrates MouseWorld-DET with multiple independent tracking methods to reduce identity switches and limit error propagation. MouseWorld-Track establishes high-confidence anchor frames in which all animals are clearly detected and separated. These anchors initialize bidirectional mask tracking using SAM 2.1^31^, supplemented by detector-based linking and independent tracking checkpoints. Animal identities are assigned through agreement between multiple sources, while ambiguous intervals are flagged for review. This approach limits propagation of errors arising during close interactions.

We evaluated tracking reliability across seven recording groups, comparing MouseWorld-Track with the model configurations specified in Methods. We counted reference-derived identity-fix events—identity switches, assignments to incorrect objects, tracking losses and animals never found—and normalized them by recording duration. MouseWorld-Track had the lowest observed pooled identity-fix rate, with 46 fixes per hour compared with 120 for SAM 3.1, 282–592 for SAM 2.1 variants, and 644–1,602 for SLEAP^2^, UDMT^32^, idtracker.ai^33^ and DeepLabCut SuperAnimal^10^ **(Fig. 5a,b)**. Of the scored clips or windows, 86% had no identity-fix event **(Fig. S7b)**. MouseWorld-Track maintained consistent identities in recordings of multiple freely interacting mice **(Fig. 5a,c)**. These findings suggest that combining independent tracking evidence can improve identity consistency and reduce reference-derived tracking errors during complex social interactions.

**Figure 5.**
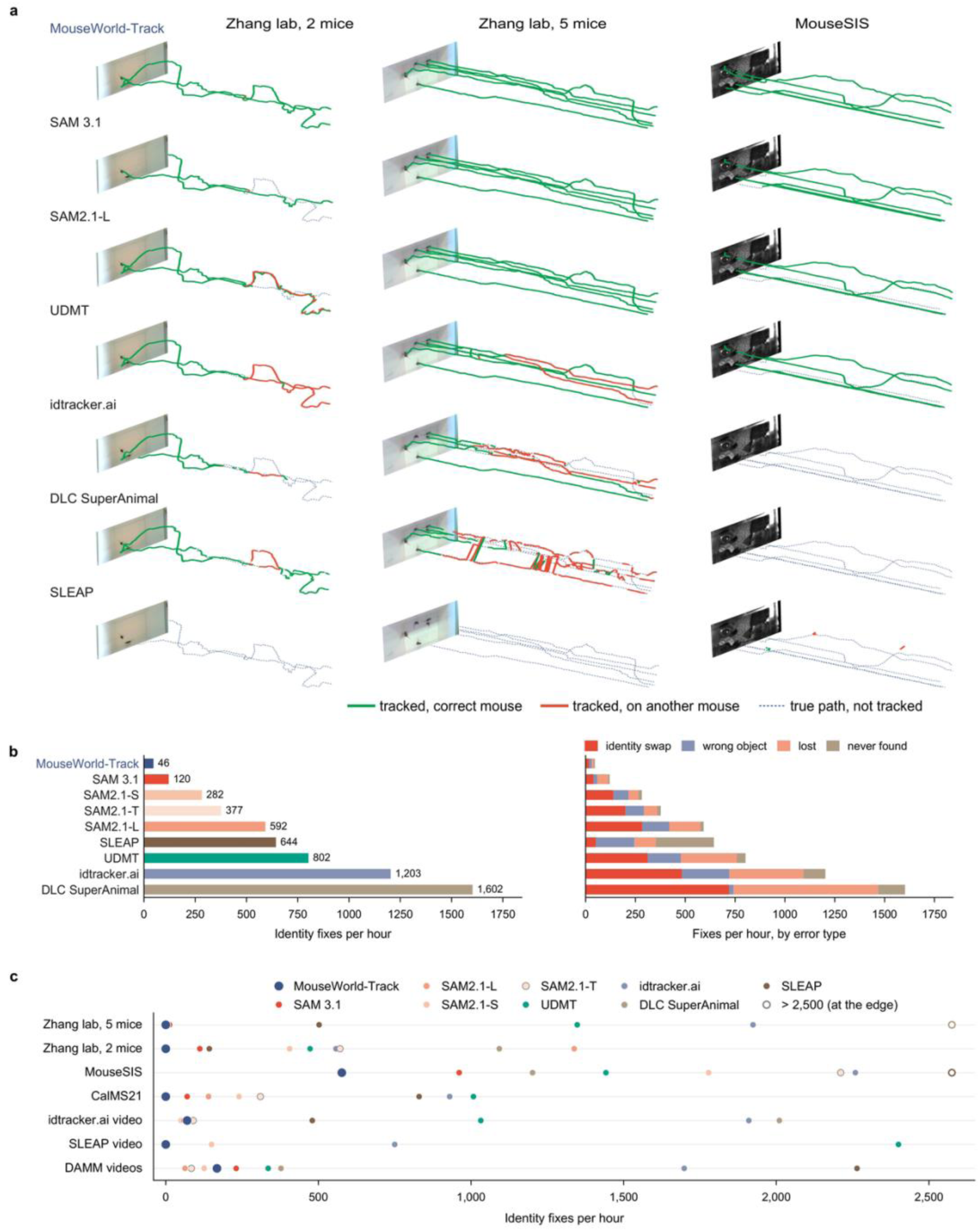
Multi-animal identity tracking. **a**, Trajectories from two– and five-mouse Zhang laboratory recordings and MouseSIS. The third axis is time. Green follows the correct mouse, red follows another mouse and dashed dark blue marks an untracked reference path. Examples were selected from fully annotated held-out evaluation windows in which MouseWorld-Track tracked correctly and SAM 3.1 or SAM2.1-L made errors. **b,** Reference-derived identity fixes divided by total recording time. The left plot shows the hourly rate. The right plot separates identity swaps, assignments to the wrong object, lost tracks and animals never found. Human editing time was not measured. **c,** Fix rates for each method and recording source. The idtracker.ai and SLEAP videos are reference recordings for those tools. Larger blue points denote MouseWorld-Track. Open circles at the right edge indicate more than 2,500 fixes per hour.

### Cross-laboratory generalization and extension to other species

Generative models may have encountered public animal recordings during pretraining. To assess transfer beyond public benchmarks, we evaluated detection and tracking on independently collected recordings from four laboratories, including social interaction recordings from our laboratory, parenting experiments from the Wu laboratory, four-mouse recordings from the Hu laboratory, and behavioral recordings of mice wearing head-mounted miniscopes from the Hamilton laboratory **(Fig. 6a–c)**. MouseWorld-DET achieved 99% detection recall in Wu laboratory recordings, 96% in Hu laboratory recordings and 94% in our laboratory recordings. MouseWorld-Track preserved correct identities in 93% of scorable reference frames in the four-mouse Hu recordings, while identities were retained in all scored reference frames of the single-animal Wu and Hamilton examples. Consistent tracking was also observed in five-mouse recordings from our laboratory **(Fig. 6a–c)**.

**Figure 6.**
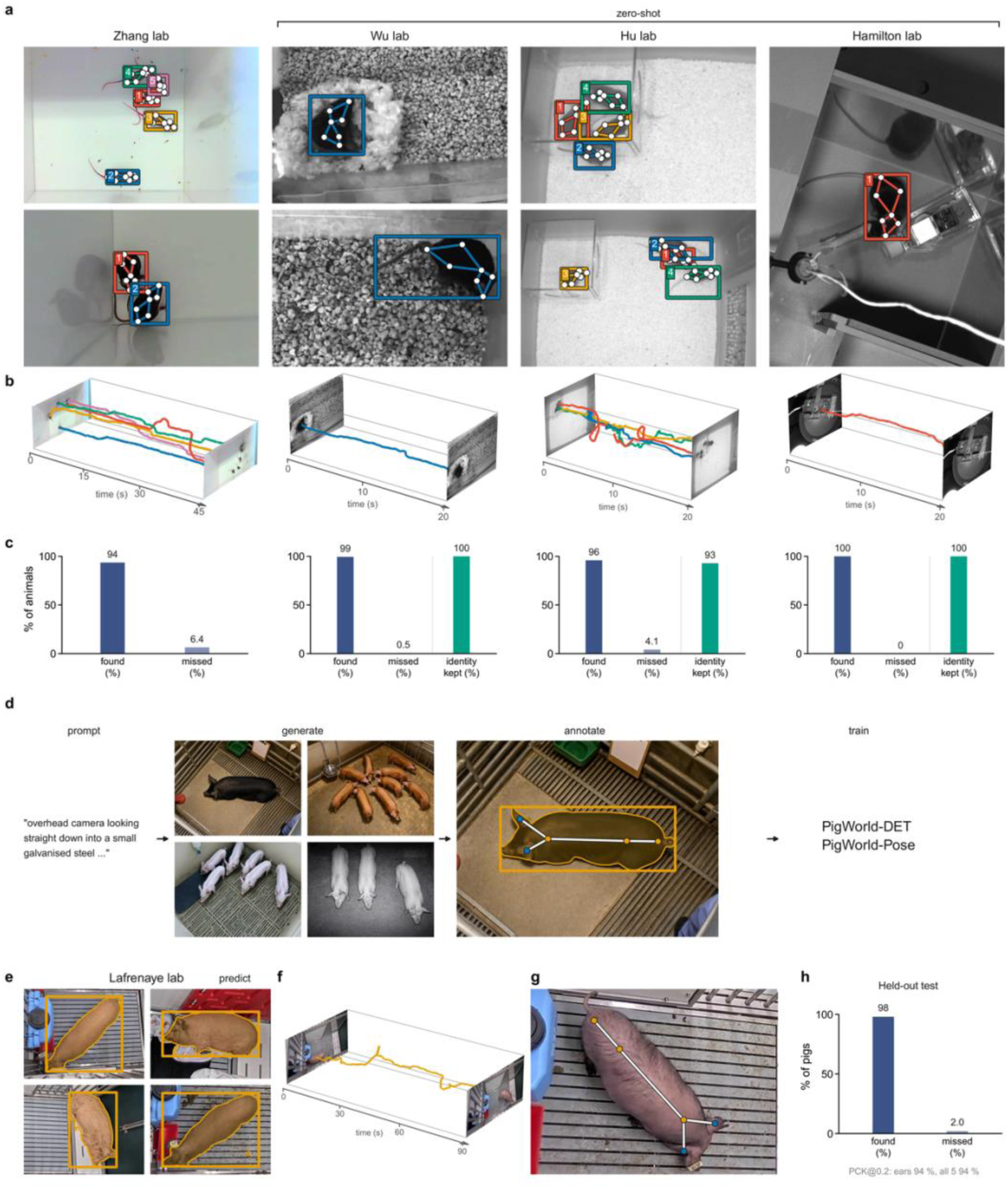
Cross-laboratory and cross-species validation. **a**, Example frames from the Zhang, Wu, Hu and Hamilton laboratories show detection boxes and anatomical keypoints, with colors and numbers distinguishing displayed identities. Two frames are shown for each of the first three laboratories and one for Hamilton. The bracket identifies external-laboratory transfer to Wu, Hu and Hamilton recordings. MouseWorld-DET and MouseWorld-Pose task-specific training used only generated MouseWorld data; all reported test recordings were held out from task-specific training and model development (Methods). Reference annotations for the Wu, Hu, Hamilton and minipig evaluations were established through model-assisted human-in-the-loop annotation. **b,** Space–time trajectories for the four laboratory recording sources in a. Colors distinguish tracked identities within each recording. The third axis is time; displayed windows span approximately 45 s for Zhang and 20 s for each of Wu, Hu and Hamilton. **c,** Detection and identity retention by laboratory. Found and missed are percentages of annotated mouse instances. Detection rates are 94%, 99%, 96% and 100% for Zhang, Wu, Hu and Hamilton, respectively; missed rates are 6.4%, 0.5%, 4.1% and 0%. All four laboratories used MouseWorld-DET; the Hamilton recordings were processed with the integrated AnimalWorld workflow. Green bars show the fraction of scored reference frames in which all reference mice retained their initially linked identity: 21/21 (100%) for Wu, 13/14 (93%) for Hu and 20/20 (100%) for Hamilton. Each identity example is one recording. Detection sample sizes are 2,115, 187, 1,562 and 20 annotated mouse instances across frames for Zhang, Wu, Hu and Hamilton, respectively. Hamilton is a single-recording demonstration. Labels show independently rounded values. **d**, Yucatan minipig dataset construction. Text prompts guide generation of images, which are annotated with boxes, masks and keypoints for task-specific training of PigWorld-DET and PigWorld-Pose from pretrained initialization (Methods). **e,** Example detection and segmentation predictions on real recordings of Yucatan minipigs. Boxes and masks indicate the detected animal. **f,** Space–time trajectory of a tracked minipig over approximately 90 s. **g,** PigWorld-Pose keypoint predictions on a real minipig recording from the Lafrenaye laboratory. **h,** Minipig detection and pose evaluation after task-specific training on generated images. Separate real recordings were used for model selection; the final evaluation recordings were held out (Methods). PigWorld-DET found 98% of 300 annotated minipig instances across frames and missed 2.0%. PigWorld-Pose achieved 94% PCK@0.2 for the ear landmarks and 94% across all five landmarks.

To test whether generated species-specific training data could also support downstream analysis beyond mice, we applied the same generative data construction and model training strategy to Yucatan minipigs, establishing PigWorld using generated Yucatan minipig images for task-specific training **(Fig. 6d)**. Using generated recordings and annotations, we trained PigWorld-DET and PigWorld-Pose for detection, segmentation and anatomical keypoint estimation. On held-out real recordings of Yucatan minipigs, the models achieved 98% detection recall and 94% PCK@0.2 for both ear landmarks and the full five-landmark set **(Fig. 6e–h)**. Together, these results support the applicability of MouseWorld across laboratories and experimental settings and provide initial evidence that AnimalWorld can be extended to other species using generated training data.

## Discussion

In this study, we developed AnimalWorld to connect generative models with species-specific dataset construction and animal behavior analysis. Using mice, we combined literature-guided generation, augmentation and model-assisted human-in-the-loop annotation to establish MouseWorld and support downstream detection and pose estimation. Integration with identity-preserving tracking enabled analysis of real recordings, with evaluation across datasets and laboratories. Applying the same workflow to Yucatan minipigs demonstrated its extension to another species. Together, these results support generative data construction as a complementary approach to improving model generalization by expanding species-specific training-data coverage.

Over the past decade, DeepLabCut^1,9^, SLEAP^2^ and Lightning Pose^12^ have advanced animal pose estimation and behavior analysis by enabling accurate models to be trained with relatively small annotated datasets, reducing manual labeling effort. In parallel, large vision models such as CLIP^34^, DINOv2^35^ and Segment Anything^25^ have demonstrated that training on large, diverse image collections can support transferable representations and strong performance across tasks and datasets. Vision-model scaling studies^14,15^ further show that training-data scale and model capacity jointly contribute to performance. These developments underscore the value of collecting large-scale datasets of real animal recordings and making them publicly accessible. Substantial community effort has established public datasets^36,37^ for laboratory animal research, particularly for mice, including resources such as CalMS21^30^ and TopViewMouse-5K^10^. Yet, expanding these resources to capture the diversity of animal appearances, backgrounds, illumination and experimental apparatus remains challenging for individual laboratories^9,10^. Earlier virtual-animal approaches^38–42^ demonstrated the value of simulated imagery for animal pose-estimation training. Recent image and video generation models^16,17^ offer an accessible route to scaling dataset construction^43,44^ by reusing visual representations learned from large image and video collections. This approach can reduce animal use when additional recordings would otherwise be collected specifically for training-dataset construction, consistent with the goal of reducing animal use in research^45^. As a complementary capability, generation-based augmentation^21,23,46^ can diversify existing annotated images by changing animal appearance and the surrounding environment. Pose annotations can be reused when body geometry and keypoint visibility are preserved and verified through human review **(Fig. S3c)**. Supplying annotated reference images can therefore extend existing training resources while preserving previous annotation effort.

In this study, we demonstrated that generated training data can support commonly used detection, segmentation and pose-estimation architectures, with trained models integrated into identity-preserving tracking. The images, masks and keypoint annotations produced by AnimalWorld provide reusable training resources that can be adapted to newly developed models and species-specific analysis workflows. This approach complements both methods that learn efficiently from small annotated datasets and larger transformer-based vision models^13–15^ that benefit from training at scale. Animal-specific pretraining^10^ and studies of generated training data^43,44^ support the value of diverse training resources for learning transferable representations. Generated datasets could support the initialization of species-specific pretrained models within DeepLabCut^1,9^ and SLEAP^2^, while AnimalWorld models could provide initial keypoint proposals for human correction, reducing the labeling needed to begin a new project. Users could then refine annotations and adapt models to their own recordings, including custom anatomical landmarks and specialized experimental designs not adequately represented by generative models. Our comparisons evaluated transfer of released pretrained configurations, rather than DeepLabCut^1,9^ and SLEAP^2^ after dataset-specific training or adaptation; differences in training-data coverage^10^ may contribute to the observed performance gaps.

Scalable dataset construction may be particularly valuable for species studied by relatively few laboratories, for which access to animals, suitable recordings and annotated training data can be limited^40,42^. Generated examples show the range of animal forms that can be represented **(Fig. S2)**, and our application to Yucatan minipigs demonstrates extension of the workflow beyond mice **(Fig. 6d–h)**. However, rare species and specialized recording conditions may be underrepresented in the data used to pretrain image and video generation models. This could limit the faithful reproduction of settings such as infrared imaging or recordings acquired under very dim visible light. Infrared recordings remained challenging in our transfer evaluations **(Figs. 3c and S5)**. Generated scenes also do not always match the specified animal number^47^, camera perspective and spatial configurations **(Fig. S8)**, and generated datasets may not fully capture the complexity of real experimental environments^48^. Extending downstream validation to additional species and behavioral analyses will require community effort. Shared evaluation recordings, species-specific anatomical definitions and independent validation on real data will be important for establishing the suitability of these resources for each intended application. AnimalWorld’s modular organization allows advances in generation and annotation models to be incorporated alongside iterative refinement guided by performance on real recordings.

## Methods

### Animal ethics

All animal procedures performed at Virginia Commonwealth University, including mouse recordings from the Zhang, Hu and Hamilton laboratories and Yucatan minipig recordings from the Lafrenaye laboratory, were approved by the university’s Institutional Animal Care and Use Committee and conducted in accordance with institutional guidelines. Animal procedures associated with the Wu laboratory recordings complied with the National Institutes of Health Guide for the Care and Use of Laboratory Animals^49^ and were approved by the Institutional Animal Care and Use Committee of the Icahn School of Medicine at Mount Sinai.

### Software architecture and workflow

AnimalWorld was organized as a modular workflow connecting literature retrieval, prompt construction, image and video generation, annotation, dataset assembly, model training and deployment **(Fig. 1a)**. The Python implementation stores species descriptions, visual vocabulary, anatomical landmarks and model choices in project configuration files. Literature records, prompt manifests, generation metadata, proposed labels, review decisions and trained-model records are saved separately, allowing stages to be resumed and their outputs traced to source units. Literature adapters retrieve records from PubMed or Europe PMC, cache responses and retain publication identifiers, titles, abstracts and bibliographic metadata. The taxonomy module matches case-insensitive keyword rules to titles and abstracts, counts supporting records and adjusts prompt-category sampling weights. Unmatched frequent phrases are reported as candidates for vocabulary expansion. A seeded template writer combines independently sampled categories and records the selected values, animal count, image dimensions, positive and negative prompts, seed and source-unit partition. An optional language-model adapter expands the category vocabulary before deterministic prompt construction. Generation adapters operate on the prompt manifest as a resumable work queue. The supplied implementation includes local Qwen image^50^ and Wan video^51^ adapters and a configurable HTTP image-generation API adapter for commercial services. The models and platforms tested for dataset construction, generation benchmarking and species-coverage demonstrations included Qwen-Image 2.1, Wan 2.2, Sora^52^, Sora 2^53^, Seedance 2.0^54^, Gemini Omni Flash^55^, Google Flow, Seedance 2.5, Grok Imagine, Grok Imagine 1.5, HappyHorse 1.1, Kling 3.0, LTX-2 family (LTX-2.3 Pro)^56^, Luma Ray3.2, MiniMax H3, Veo 3.1^57^, Wan 2.6 and OpenAI GPT-Image-2^58^. Additional generators can be incorporated through provider APIs using model-specific adapters, including Google’s Nano Banana image models, FLUX, Adobe Firefly, Ideogram and Stability AI’s Stable Image. Extracted video frames retain their parent generation-unit identifier and frame index; generation logs retain output provenance and timing information. Dataset construction assigns all accepted frames from a generation unit to the same training or validation partition and writes a per-image manifest. Proposal models produce boxes, masks or keypoints in a common label representation. Configurable checks filter predictions by confidence, object area, agreement with the requested animal count and image-border overlap. The desktop annotator supports correction and acceptance or rejection of proposals; review records retain status, origin and review time. Automatic acceptance is a separate, optional mode and is disabled by default. Only accepted label records enter dataset construction. Labels can be exchanged with COCO^59^, YOLO^28^, DeepLabCut^1^ and SLEAP^2^, and accepted datasets can include top-down pose crops. A configurable accepted-image threshold gates model training, and trained checkpoints can be selected as proposal models in later annotation rounds. The software provides RF-DETR^27^ and Ultralytics^28^ training interfaces; DeepLabCut^1^ and SLEAP^2^ training uses exported labels in the corresponding external environments. MouseWorld denotes the complete mouse training resource assembled for this study. Task-specific datasets, model configurations and evaluation procedures are described below.

### Literature survey and prompt construction

For the MouseWorld dataset, we used a literature map comprising 47,358 mouse-related publications to organize the conditions represented in the generation workflow **(Fig. 1b)**. The map was visualized using uniform manifold approximation and projection^60^. The associated taxonomy described strain and coat appearance, animal number, behavioral context, camera configuration, illumination and experimental arena. These categories guided prompts describing combinations of animal appearance and recording conditions. Prompts specified single or multiple animals, their appearance and behavioral context, and the surrounding experimental scene. Experimental contexts included cages, open fields, mazes and operant apparatus, with additional variation in bedding, lighting, viewing angle and head-mounted equipment. Prompt-derived categories described the requested content; observed image properties were characterized separately in the dataset inventory.

### Dataset characterization and source partitions

We summarized visual coverage as percentages, using one observation per source frame before augmentation. Mouse number, coat appearance and illumination were estimated from SAM 3.1^26^ instance masks and image statistics; arena and apparatus categories were taken from prompt records. Counts of mice per scene included empty scenes, one, two, three, four to five, six to seven and eight or more mice. Coat categories were black, gray, brown or agouti, white, mixed, dyed or marked, and unclassified. Lighting categories were standard, bright, dim, red and infrared-like or grayscale. Arena categories described cages, open fields or arenas, operant chambers, mazes and other apparatus. Arena information was unavailable for commercial frames without a prompt record. Coat summaries excluded empty frames. Prompt-derived arena categories and image-derived appearance classes were treated as descriptive metadata. We partitioned the generated inventory by source unit, with no source-unit identifier appearing in both training and validation partitions. Transformed copies followed the partition of their source frame. This partition describes the generated inventory; task-specific model-training subsets and real-data evaluation partitions are described below. MouseWorld-DET and MouseWorld-DET-Lite were trained exclusively on generated MouseWorld images and their augmented variants. Real recordings and composites incorporating real backgrounds were not included in their task-specific training subsets. Real datasets used in the separate evaluation and comparison workflows included CalMS21^30^, JAX^61^, MouseDet, Zhang-laboratory recordings, DAMM^37^, TopViewMouse5K^10^ and MouseSIS^36^. MouseWorld-Pose likewise used only crops derived from generated MouseWorld images and their augmented variants. Real CalMS21 crops were used in the separate controlled pose-training experiments described below.

### Model-assisted annotation and human review

The annotation workflow combined instance proposals from segmentation models with anatomical keypoints from an intermediate pose model **(Figs. 1d and 2c)**. Human review removed false object detections and corrected model-proposed annotations. Accepted annotation batches were available for subsequent proposal-model refinement. The species-specific annotation formats included bounding boxes, masks, keypoints and within-clip identity labels. Seven anatomical landmarks were recorded for each mouse: nose, left and right ears, neck, left and right hips, and tail base. Clips were watched and confirmed at clip level; most keypoints originated from tracked model proposals rather than manual placement. The review summary categorized instances as accepted unchanged, accepted after edits, predicted gap fills or placed by hand **(Fig. S3b)**. Review categories summarize clip-level decisions; individual keypoint edits and frame-level inspection coverage were not recorded. Keypoint annotations were exported in COCO^59^ format and in a table with one row per keypoint. Clip metadata recorded dimensions, frame rate and approval information. Instance identifiers were consistent within a clip and were not used to link animals across independently generated clips. To reconstruct the annotated frames, videos were decoded sequentially using OpenCV and aligned to annotation frame indices, avoiding direct seeking that could shift labels in long-GOP videos.

### Quality control of generated images and annotations

Quality control screened generated content and proposed annotations for target plausibility, expected animal counts, mask and track consistency, border truncation and near-duplicate content **(Fig. S3a)**. The automated quality assessments were separate from human approval of keypoint annotations. Automated agreement analyses compared SAM 3.1^26^, MouseWorld-DET and agent-derived annotations; these measured consistency between annotation procedures. These automated checks assessed annotation consistency rather than independent anatomical or species-label accuracy.

### Conventional and generation-based augmentation

We distinguished new generated content from repeated listings and pixel-transformed copies. Generation and augmentation produced a MouseWorld collection comprising approximately 1.32 million frames, including repeated listings, polarity-inverted copies and photometrically transformed versions of source images. COCO^59^ non-mouse negatives were not used in MouseWorld-DET task-specific training. Generation-based augmentation used Qwen-Image 2.1^50^ to edit MouseWorld source crops while retaining the existing keypoint coordinates **(Fig. S3c)**. The evaluated text-editing prompts changed the floor and coat appearance while requesting preservation of framing. Pilot crop sizes were informed by TopViewMouse5K images, making this a target-informed editing experiment. Label-preservation checks were assessed separately from the visual plausibility of the edited images. The automated label-reuse check applied SAM 3.1 with the mouse concept to the edited image. A passing image required a mouse mask containing the reused keypoints, a skeleton-span check within bounds 0.55–1.25 and no additional mouse. The pilot compared untouched crops, two text-prompt versions, a camera post-processing variant and two methods using real reference images. Pass-rate intervals were Wilson 95% intervals^62^ over images. Real-reference two-image edits were excluded from MouseWorld. Label preservation was assessed in the pilot, not across the complete editing collection; conventional inversion and photometric transformations were evaluated separately from generative editing.

### Mouse detection and segmentation models

MouseWorld-DET used RF-DETR-Seg-L^27^ initialized with COCO-pretrained weights^59^ and trained exclusively on generated MouseWorld images and their augmented variants. The generated training and validation partitions were separated by source generation unit. The model was selected using the MouseWorld validation set and applied with a detection-score threshold of 0.20. MouseWorld-DET-Lite used YOLO11s-seg^28^ trained exclusively on generated MouseWorld images and their augmented variants, with a score threshold of 0.10 for the broad detection benchmark. Both detectors used task-specific subsets of MouseWorld. Their instance predictions supplied detection outputs and inputs to subsequent tracking and pose-estimation workflows **(Fig. 1e)**.

### Controlled detection and pose-training comparisons

For the matched-budget detection comparison, YOLO11s-seg models were initialized from COCO weights and trained with 768-pixel inputs for 24,000 batches of 16 images. For each real source X (CalMS21, TopViewMouse5K, JAX^61^ or MouseSIS), we compared X alone, X combined with the generated MouseWorld subset, and the generated subset alone. Mixed training sampled the component sources equally. Each arm used three seeds and was evaluated using its final weights, without selecting an intermediate checkpoint. Box average precision at intersection-over-union 0.5 (AP50) was calculated on the other three public real test sets and averaged across them. In-house recordings were excluded from these averages **(Figs. 3d and S4a)**. The matched crop-pose comparison used YOLO11s-pose initialized from COCO, 256-pixel crops and the same MouseWorld-DET bounding boxes for all arms. Training inputs comprised CalMS21 crops, generated crops or their combination, with approximately 15,240 updates per arm. The four conditions were real-only training, real data with conventional augmentation, generated-only training and generated-plus-real training. Conventional augmentation combined polarity inversion with probability 0.5, photometric transformations and scale/translation. The real-only condition used one seed and the remaining conditions used three. Checkpoints were selected using validation performance, and operating thresholds were set using a separate selection set. CalMS21-B was retained as a training-source reference for conditions using CalMS21 training data **(Fig. S4b)**.

### Mouse pose estimation and model selection

MouseWorld-Pose used a top-down workflow: MouseWorld-DET localized each mouse, and a YOLO11s-pose model processed a square crop centered on its detection box. Crop side length was 1.3 times the longer box dimension, with a minimum of 16 pixels, and crops were resized to 256×256 pixels. The pose-estimation workflow applied gamma correction with exponent 0.5 only to dark crops whose median and 99th-percentile gray levels were below 30 and 128, respectively. Pose inference used a score floor of 0.01 and selected the highest-scoring instance within one-quarter of the crop width of its center, or the highest-scoring instance if none met that criterion. Keypoint coordinates were transformed back to the original frame. The seven landmarks were the nose, left and right ears, neck, left and right hips and tail base. MouseWorld-Pose was trained exclusively on crops from generated MouseWorld images and their augmented variants. Model selection used separate SLEAP open-field frames and an additional selection set, independently of the final evaluation recordings; these real selection images were not used for pose-model weight updates. The default detection threshold was 0.20 **(Fig. 4a)**. Pose comparators were a CalMS21-trained top-down DeepLabCut^1^ model, DeepLabCut SuperAnimal-TopViewMouse^10^ and the pretrained SLEAP^2^ open-field model. The five evaluation groups and the comparison models’ training-source relationships are described below.

### Identity tracking implementation

MouseWorld-Track associated detections over time to produce identity-labeled trajectories. The pooled benchmark used MouseWorld-DET detections. The Wu and Hu demonstrations used a fixed tracking configuration. The Hamilton deployment used the integrated AnimalWorld workflow, combining MouseWorld-DET, MouseWorld-Track, SAM 2.1 masks and automatic zoom; SAM 3.1 was not part of that workflow. The tracking algorithm combined detector and video-segmentation predictions at an analysis rate of approximately 10 frames s−1. Detector masks with scores of at least 0.25 were retained after containment suppression at 0.8 of the smaller bounding-box area; masks containing fewer than 30 pixels were discarded. A body-length scale was estimated as twice the square root of the median mask area among detections scoring at least 0.40. Anchor frames contained the expected number of confident mice with centroids separated by more than 0.8 body length. For persistently huddled groups, the implementation relaxed this criterion to 0.4 body length and at most 5% overlap of the smaller mask when strict anchor frames covered less than 5% of the window. Released SAM 2.1-L^31^ weights propagated detector masks forward and backward from the first and last anchors. The association module can also incorporate additional SAM 2.1 runs seeded with a second detector checkpoint and SAM 3.1 text-prompt tracks when those outputs are available. Contact intervals between anchor frames triggered local SAM 2.1 propagation from both ends at the native camera rate. Intervals lasting at least 1 s also triggered native-rate detector linking. Each valid track voted for the identity correspondence between interval endpoints, using a 0.35-body-length association radius; duplicate or missing tracks abstained. Tracks sharing model and propagation direction collectively received one vote, preventing repeated runs from counting as independent evidence. Linear assignment^63^ selected the correspondence maximizing the summed votes.

Framewise agreement estimates contributed only tie-breaking weights, and unresolved contacts were flagged for review. Within a contact interval, dynamic programming selected joint animal positions that minimized displacement while favoring detector support and agreement among tracking methods. For the pooled benchmark, the implementation additionally merged small detector fragments, handled unresolved overlapping pairs, corrected brief excursions and checked detector support at window edges. Interior missing runs of at most five analysis frames were linearly interpolated with reduced confidence; longer gaps were logged as uncertain. These procedures used predictions rather than reference annotations. The implementation and inference configurations are available in the AnimalWorld repository.

### Real recording datasets and evaluation design

We evaluated detection, pose estimation and identity tracking on real recordings separately. All available evaluation recordings were included. Animals were not assigned to experimental groups specifically for AnimalWorld. Final evaluation data were held out from task-specific training, checkpoint and operating-threshold selection, and tracking-algorithm development. Model configurations and parameters were fixed before final evaluation. The broad detection benchmark comprised images from ten groups: Zhang laboratory cages, Zhang laboratory two-mouse recordings, CalMS21^30^, JAX^61^, MouseDet (in-house recordings), MouseSIS^36^, TopViewMouse5K^10^, DAMM^37^, a challenging DAMM subset and infrared recordings. Images were drawn from held-out recordings or official test partitions. The main and supplementary detection analyses used separate reference annotation sets containing 8,022 and 7,663 mouse instances, respectively **(Fig. 3a–c; Fig. S5)**. Detection comparators included SAM 3.1^26^, OWLv2^29^, MegaDetector^64^, Grounding DINO^65^, DeepLabCut SuperAnimal^10^ and SLEAP^2^. The tracking comparison included SAM 3.1^26^, SAM 2.1-S, SAM 2.1-T, SAM 2.1-L^31^, SLEAP^2^, UDMT^32^, idtracker.ai^33^ and DeepLabCut SuperAnimal^10^. Mouse pose evaluation comprised 10,000 frames in total across TopViewMouse5K-A^10^, CalMS21-B^30^, CRIM13^66^, a DeepLabCut open-field recording and a SLEAP open-field recording. TopViewMouse5K-A was reserved for final evaluation, independently of the training and model-selection data. CalMS21-B comprised sampled frames from test videos and used released MARS^3^ keypoint estimates as pose references. These references measure agreement with a pose estimator rather than independent human landmark annotations. Training-source results for the comparison models were identified separately from cross-source transfer results **(Fig. 4 and Fig. S6)**. The tracking benchmark contained two– and five-mouse Zhang laboratory recordings and public clips. The pooled evaluation comprised clips or windows from seven dataset groups and 34.9 min of video for MouseWorld-Track. UDMT had aligned results for a subset of clips **(Fig. 5 and Fig. S7)**. For long-duration validation, we evaluated additional recordings, each lasting 1 h and containing five mice (20 h in total). Each recording contained a different group of five mice, giving 100 distinct mice in this long-duration evaluation. Human reviewers examined the tracking results, and no manual corrections were needed in these recordings. This review was separate from the benchmark evaluation of reference-derived identity-fix events.

### Detection matching and performance metrics

We represented each prediction by a point: the centroid of an instance mask, the center of a predicted bounding box or the mean keypoint position, depending on the model output. Predictions and reference mice were matched one-to-one when the predicted point fell within the reference bounding box, prioritizing proximity to the box center. Matched reference animals were counted as true positives, unmatched reference animals as misses and unmatched predictions as false detections. With N annotated mouse instances, mice found (%) was 100 × TP/N and false detections per 100 mice was 100 × FP/N. Pooled estimates used summed counts across recordings rather than the arithmetic mean of recording percentages. Precision–recall curves were calculated from prediction scores using the same point-in-box matching. Curves extended to the lowest retained prediction confidence for each model. Operating thresholds in the supplementary detection analysis were 0.20 for MouseWorld-DET, 0.10 for MouseWorld-DET-Lite and 0.50 for SAM 3.1. We also evaluated threshold sweeps and separated duplicate detections from background or other false detections **(Fig. S5)**. Point-in-box average precision was treated separately from conventional box-IoU AP50 in the controlled training experiments.

### Pose matching and landmark accuracy

Predicted and reference animals were associated using linear assignment on center distance, with matches restricted to a distance of at most 0.5 reference body lengths. The supplementary comparison used anatomical landmarks shared across models and datasets: nose, ears, neck and tail base. Ear correspondence was evaluated without requiring left/right ordering. Hip landmarks were excluded because their anatomical definitions differed across datasets. For each matched, evaluable landmark, localization error was expressed relative to the reference animal’s body length. The percentage of correct keypoints (PCK) was the percentage of evaluated landmarks within the specified distance tolerance, reported at 0.05, 0.10 and 0.20 body lengths. Supplementary PCK was conditional on a mouse being detected and matched and was presented alongside the percentage of reference mice found; missed animals did not contribute to this conditional landmark denominator. The detected populations could therefore differ between models even when the same test recordings were used **(Fig. S6)**. The main pose figure reported correct-skeleton yield as a percentage of all annotated mice in each test group. At each threshold, an annotated mouse contributed a correct skeleton only if it was detected and every scored landmark fell within that fraction of its reference body length; missed animals were counted as incorrect.

### Identity tracking metrics

For the public and Zhang laboratory tracking benchmark, predicted track identities were linked to reference identities at the first frame in which every mouse was more than one body length from the others. A predicted track was assigned to its linked reference mouse when its position was within 0.5 body length of that reference. We counted identity-fix events in four categories: identity swaps, tracks assigned to non-mouse objects, losses lasting at least 0.3 s and animals never found. Short runs were merged with neighboring runs before event counting. Fixes per hour were calculated as 3,600 times the total event count divided by the total scored duration in seconds. These counts describe reference-derived errors and do not measure human editing time. Correct-identity mouse-frames were calculated as 100 times one minus the number of mouse-frames in error divided by the number of reference mouse-frames. In the external laboratory demonstrations, identity kept was a separate, stricter frame-level outcome: every reference mouse in the frame had to be detected and associated with the track linked to that mouse at its first referenced frame. External matching used linear assignment with the predicted point inside the reference box. Identity-kept percentages were computed from summed correct frames divided by scored reference frames. Each external example was one tracked recording; identity-kept percentages were restricted to scorable reference frames. Fourteen of 21 Hu reference frames were scorable **(Fig. 6c)**.

### Independent laboratory recordings

To reduce potential data leakage and bias arising from generative models’ possible exposure to publicly available mouse data during pretraining, we obtained independent recordings from several laboratories. These recordings had not been publicly released before evaluation. Mice used in the Zhang, Wu, Hu and Hamilton laboratory recordings were obtained from The Jackson Laboratory and maintained at 18–23 °C and 40–60% relative humidity. Zhang laboratory recordings used female and male C57BL/6J mice aged 1–18 months. Mice were maintained under a 12 h light/12 h dark cycle, with ad libitum access to food and water. For the Wu laboratory recordings, 12 wild-type female and male C57BL/6J mice (2–6 months old; Jackson Laboratory) were housed under a reversed 12 h light/12 h dark cycle (lights off at 07:00 and on at 19:00) in a temperature– and humidity-controlled environment (18–23 °C, 40–60% humidity), with ad libitum access to food and water. In the parental behavior assay, male or female mice aged 2–6 months were individually housed for approximately one week before testing. At the beginning of the assay, two C57BL/6J pups aged 1–3 days were introduced into each resident’s home cage, each placed in a far corner away from the resident’s resting nest. The resident’s first olfactory investigation marked the beginning of the assay, which continued for 15 min. If a pup was attacked, the assay was ended immediately and the wounded pup was euthanized. Behavior was recorded at 30 frames per second using an overhead camera (Teledyne FLIR, BFS-U3-16S2M-CS). For the Hu laboratory recordings, four female C57BL/6J mice (C57BL/6-NIBP-global knockout) were housed in groups under a 12 h light/12 h dark cycle, with ad libitum access to food and water. The mice were born on 12 January 2026 and recorded on 23 June 2026, at 5 months and 11 days of age. For the Hamilton laboratory recordings, male C57BL/6J mice aged 9–12 weeks were housed individually under a 12 h light/12 h dark cycle (lights on at 06:00 and off at 18:00), with ad libitum access to food and water. All procedures were approved by the Institutional Animal Care and Use Committee at Virginia Commonwealth University School of Medicine. The Wu and Hu evaluations used MouseWorld-DET trained exclusively on generated MouseWorld data. No real mouse recordings contributed to task-specific MouseWorld-DET training. Reference annotations for the Wu, Hu and Hamilton recordings were established through model-assisted human-in-the-loop annotation. The external mouse and minipig evaluation results were independently reviewed and validated by human reviewers. Annotators and reviewers were blinded to animal identifiers. Evaluation reviewers were blinded to model names and performance scores but could inspect predictions; training annotators could inspect suggested poses during human-in-the-loop annotation. All newly collected laboratory recordings were acquired at 30 frames per second. Unless explicitly identified as unique-animal counts, reported n values count annotated animal instances across frames.

### Pig model development and evaluation

The evaluation animals were male and female Yucatan minipigs approximately 6 months old, obtained from Sinclair Bio Resources or Premier BioSource. The animals were housed individually at the time of recording under a 12 h light/12 h dark cycle, with unrestricted access to water and 2 lb of Teklad miniswine diet 8753 daily^67^. Procedures were approved by the Virginia Commonwealth University Institutional Animal Care and Use Committee. PigWorld-DET used YOLO11s-seg initialized from COCO weights and was trained on generated images of pigs and empty pens. The detection score threshold was 0.90, selected on designated selection pens separate from the evaluation recordings. PigWorld-Pose used YOLO11s-pose initialized from the MouseWorld-Pose model trained on generated MouseWorld crops and was trained for 100 epochs on generated overhead crops annotated with five landmarks. Pose model selection used PCK@0.1 on separate selection pens; the evaluation recordings were held out. Task-specific pig training used generated images; pretrained initialization and separate selection recordings were used as described above **(Fig. 6d)**. Detection was evaluated on 300 annotated minipig instances from 12 animals recorded in the Lafrenaye laboratory. A detection was correct when matched to a reference box at an intersection-over-union of at least 0.5. Pooled recall and false detections per 100 annotated instances used the same count-based summaries as the mouse analysis, although the matching criteria differed. Minipig pose evaluation comprised 1,000 frames. Pose results were reported separately for ear landmarks and the full five-landmark set at PCK@0.2 **(Fig. 6h)**.

## Statistical analysis

For pooled detection outcomes, we summed true-positive, false-positive and reference counts before computing rates. For the main cross-dataset pose summary, we used an unweighted arithmetic mean over the groups for each model, keeping comparison models’ training-source references separate. Tracking-rate uncertainty was estimated using 10,000 percentile-bootstrap resamples^68^ of scored clips or windows, recomputing the pooled event count divided by pooled duration for each resample. Tracking-rate point estimates and 95% intervals are shown together **(Fig. S7)**.

## Data and code availability

The AnimalWorld repository (https://github.com/GuangWei-Zhang-25/AnimalWorld) provides source code, installation instructions, generation and annotation workflows, training and deployment tools, MouseWorld model weights, example recordings, reference annotations and expected outputs. The full MouseWorld training dataset will be released through the same repository upon publication and can be made available to editors and reviewers during assessment. Source code is distributed under AGPL-3.0-or-later, released model weights under AGPL-3.0 and demonstration recordings under CC BY 4.0. A coding agent was used to assist with software development; the authors reviewed and checked the resulting code.

## Author contributions

G.W.Z. and C.T. conceived and supervised the study and wrote the manuscript. G.W.Z. and H.O. developed the prompts and scripts. H.O., J.H., S.A., I.K., A.G., K.L., S.L., S.S., A.S., Z.A., W.G., A.P. and E.I. contributed to MouseWorld annotation, review and correction. A.D.L. provided the minipig recordings. J.Y. and H.Z.W. provided the parental behavior recordings from the Wu laboratory. W.H. and R.H. provided the PhenoTyper recordings. P.J.H. and K.F.H. provided the miniscope recordings.

## Acknowledgments

This work was supported by grants from the Alzheimer’s Association (Research Fellowship AARF-23-1148428), the Whitehall Foundation (Research Grant 2026-08-034), and the Animal Models for the Social Dimensions of Health and Aging Research Network (Pilot and Feasibility Award) to G.W.Z.; the Brain & Behavior Research Foundation (2026 NARSAD Young Investigator Grant 34410) to C.T.; and the National Institute on Drug Abuse (R01DA056876) and the National Institute of Allergy and Infectious Diseases (R01AI174301) to W.H. G.W.Z. also received support from the Virginia Commonwealth University Convergence Team Planning Grant and startup funding. The Animal Models for the Social Dimensions of Health and Aging Research Network is supported by the National Institute on Aging (R24AG065172). The Hamilton laboratory recordings were supported by the National Institute on Drug Abuse (R01DA058089). The Yucatan minipig recordings from the Lafrenaye laboratory were supported by the National Institute of Neurological Disorders and Stroke (R01NS128104 and R21NS126611). J.Y. and H.Z.W. received support from the Friedman Brain Institute at the Icahn School of Medicine at Mount Sinai. High-performance computing resources provided by the High Performance Research Computing (HPRC) core facility at Virginia Commonwealth University (https://hprc.vcu.edu) were used for conducting the research reported in this work.

