## Supplementary Figures for "Generative AI enables large-scale dataset construction for generalizable animal behavior analysis"

*Correspondence should be addressed to C. Tao (can.tao@vcuhealth.org), or G.W.Zhang (guangwei.zhang@vcuhealth.org).

### Supplementary Figure 1

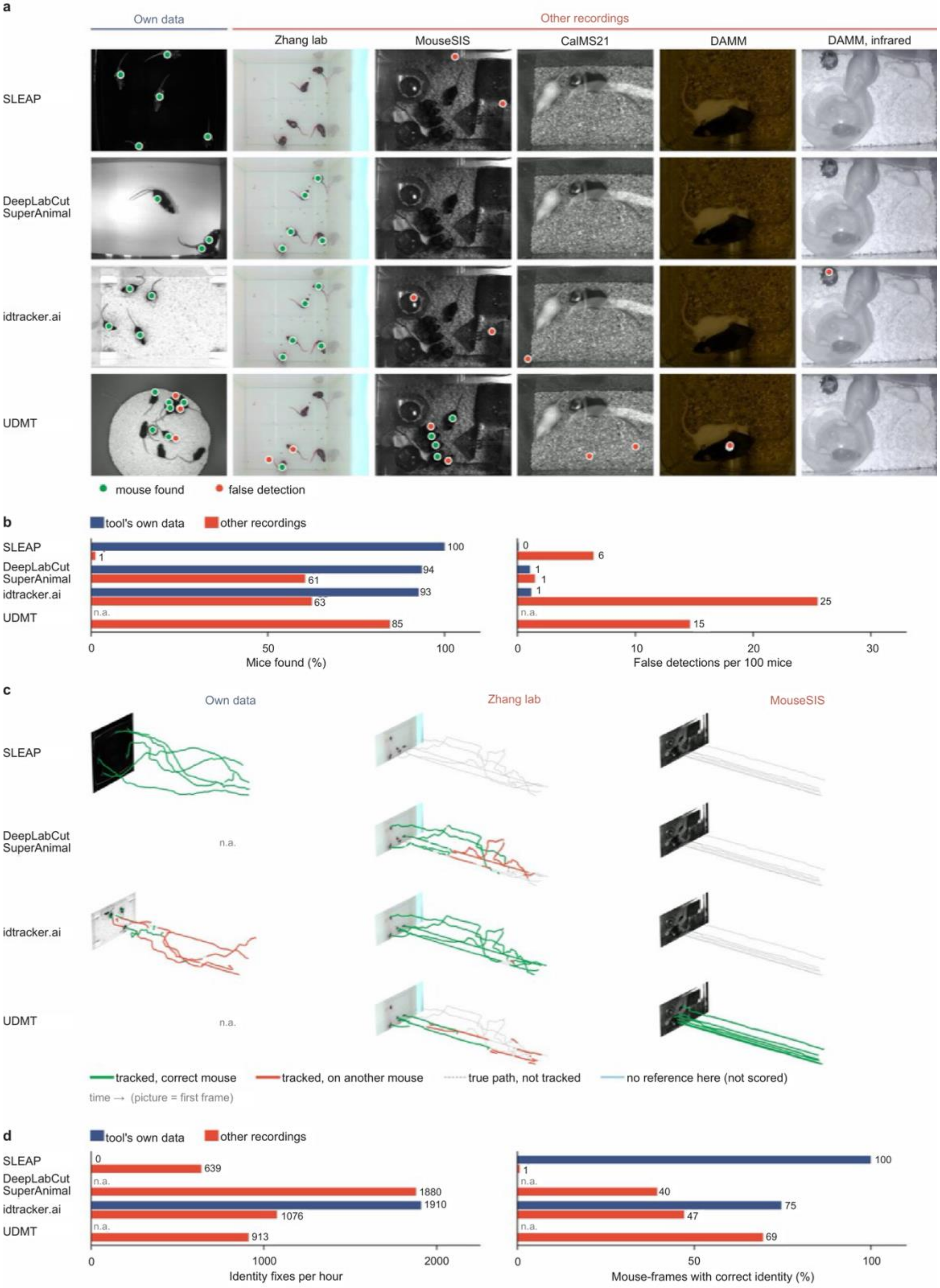

**Supplementary Figure 1. Detection and identity tracking on each tool’s reference data and on other recordings.**

**a,** Outputs on each tool’s reference data and on recordings from the Zhang laboratory, MouseSIS, CalMS21 and DAMM. Green marks a detected mouse, red a false detection and an unmarked mouse a miss.

**b,** Pooled recall and false detections per 100 reference mice. Blue indicates each tool’s reference data and red indicates other recordings. Video predictions were matched one-to-one within half a body length. SuperAnimal’s reference test used TopViewMouse5K still images and point-in-box matching.

**c,** Trajectories on each tool’s reference recordings, a five-mouse Zhang laboratory recording and MouseSIS. Time runs from left to right. Green follows the correct mouse, red follows another mouse, dashed gray marks an untracked reference path and pale blue periods lacked reference annotations and were excluded from scoring.

**d,** Reference-derived identity fixes per hour (left) and percentage of reference mouse-frames with the correct identity (right). Fixes include identity swaps, tracks on non-mouse objects, losses of at least 0.3 s and mice never found. Track identities were assigned at the first frame with all mice more than one body length apart. A correct track lay within half a body length of its assigned reference mouse.

Other-recording estimates used 58,226, 59,209, 47,209 and 55,529 reference mouse-frames for SLEAP, SuperAnimal, idtracker.ai and UDMT, respectively. Reference-data estimates used 983 mouse-frames for SLEAP, 94 mice in 82 images for SuperAnimal detection, and 12,000 mouse-frames from crossing-rich windows sampled at approximately 8 frames per second for idtracker.ai. UDMT was initialized with reference positions on Zhang recordings and SAM 3.1 detections on public recordings.

n.a., unavailable. SuperAnimal had no reference-video evaluation. UDMT detection outputs could not be aligned to the corresponding reference data, and no reference-data tracking score was available. Reference sources and evaluation samples differed among configurations. Results assess transfer of the released configurations without dataset-specific training or adaptation.

### Supplementary Figure 2

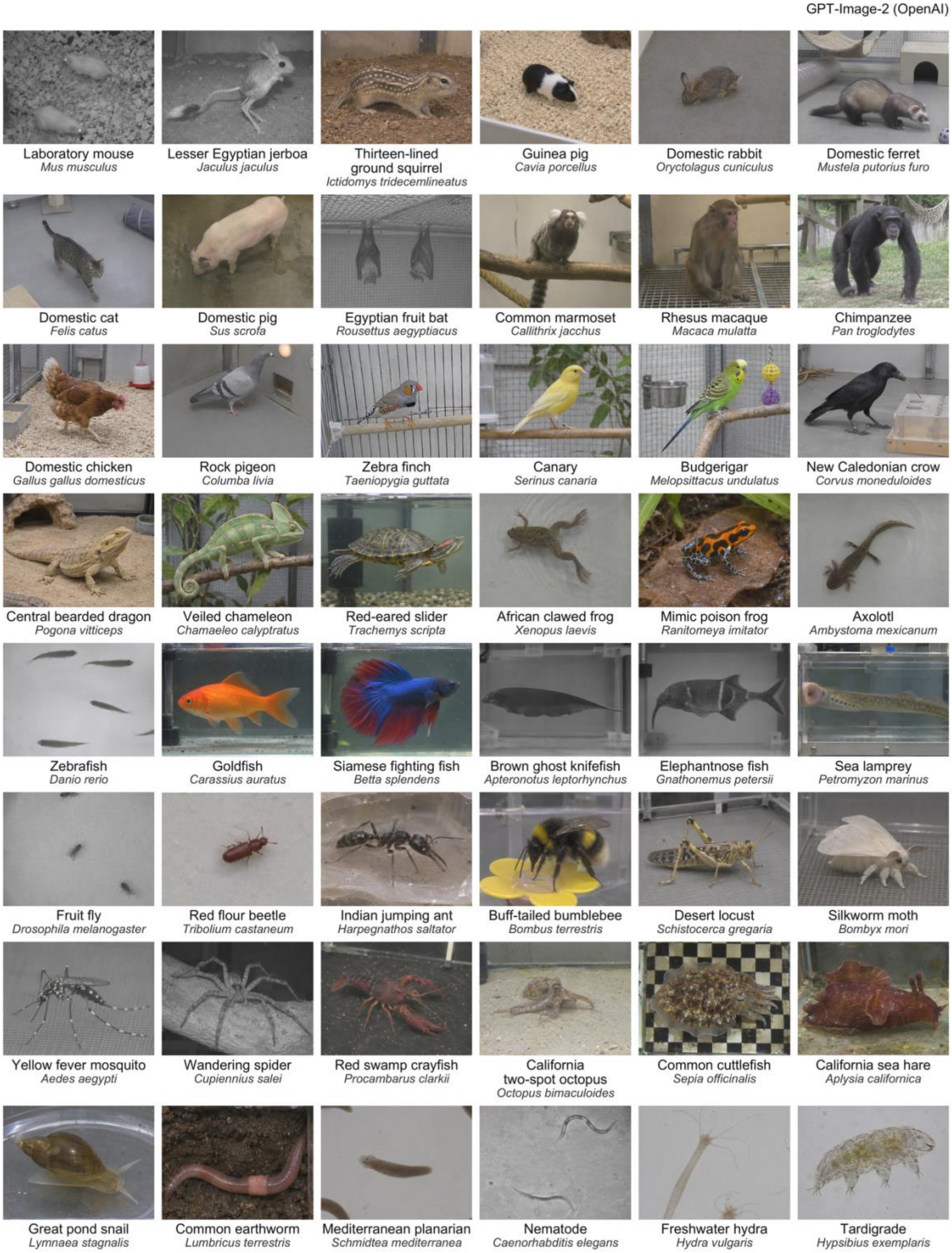

**Supplementary Figure 2. Generated images spanning 48 animal species.**

Representative images of 48 animal species generated using OpenAI GPT-Image-2, spanning mammals, birds, reptiles, amphibians, fishes and diverse invertebrate groups. Common and scientific names are shown beneath each example. The montage illustrates generated species and contexts; downstream models were validated for mice and Yucatan minipigs.

### Supplementary Figure 3

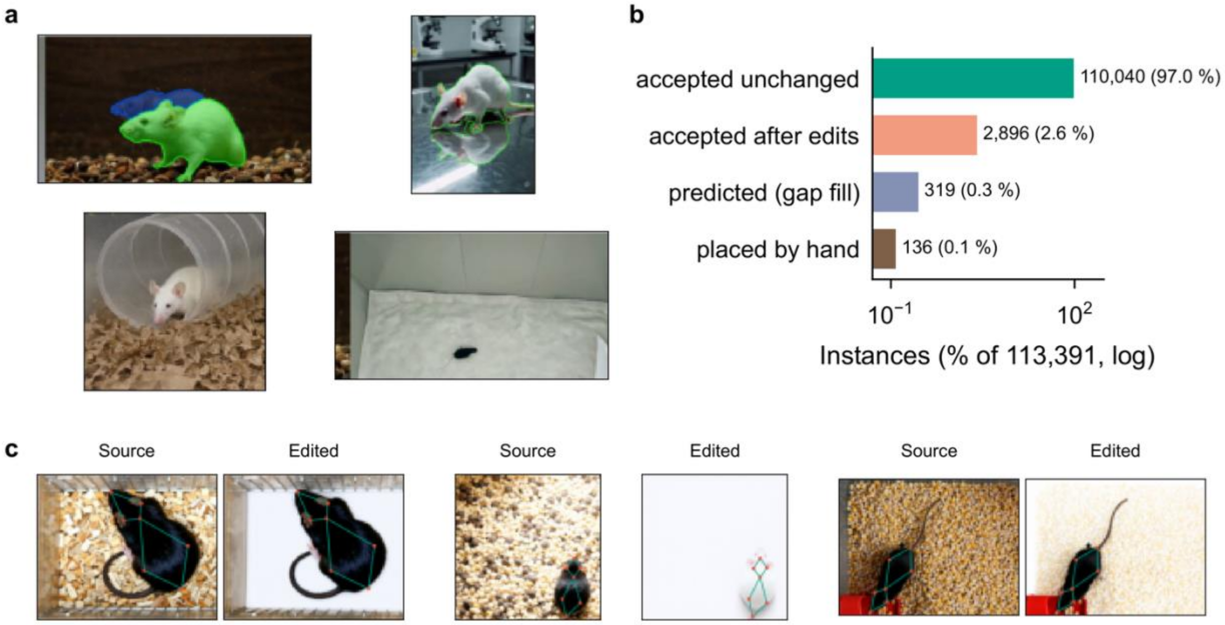


**Supplementary Figure 3. Data curation and annotation reuse.**

**a,** Representative generation and annotation failures removed during curation, in reading order: a count mismatch with two masks for one expected animal, a reflection included in the mask, a rat-like generated animal and a small distant mouse missed by the proposal model. Examples illustrate failure types identified during curation; overlays show the proposed annotations.

**b,** Keypoint annotation outcomes for 113,391 instances: 110,040 accepted unchanged, 2,896 accepted after edits, 319 predicted for gap filling and 136 placed by hand. Two reviewers assessed the clips; automatic acceptance was also used. Final approval was recorded at clip level; per-keypoint edit histories were not retained, so correction magnitudes cannot be reconstructed.

**c,** Three paired MouseWorld source crops and Qwen-Image-2.1 single-image edits using the floor-and-coat editing prompt. The editing prompt changed the floor and coat appearance while asking to retain framing. The same keypoints and skeleton are drawn on each source/edit pair; they were reused rather than newly annotated. Pilot crop dimensions were taken from TopViewMouse5K examples, making these target-informed edits.

### Supplementary Figure 4

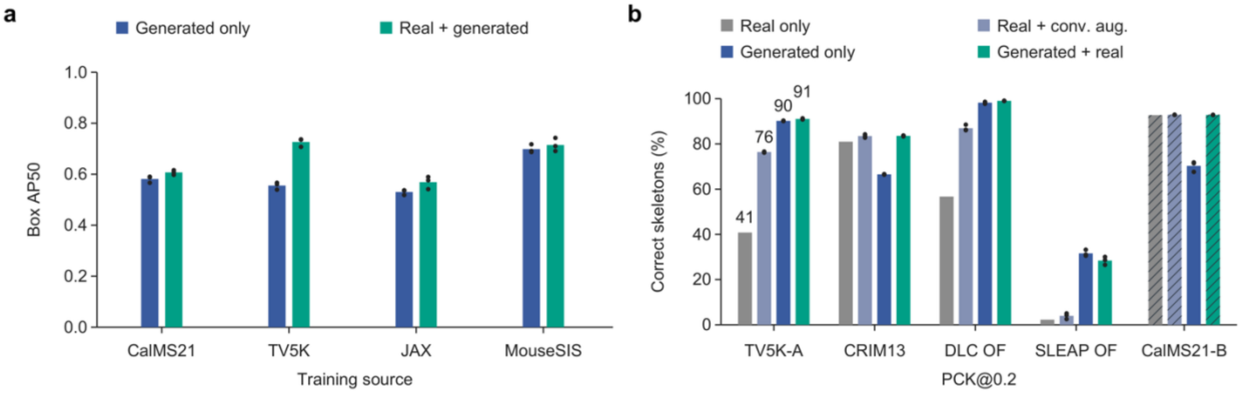


**Supplementary Figure 4. Additional controlled training-data comparisons.**

**a,** Generated-only versus generated-plus-real training in the matched-budget detection experiment. For each real source X, the generated MouseWorld subset was used alone or combined with X in equal shares. YOLO11s-seg architecture, COCO initialization, 24,000 batches of 16 images and final-checkpoint evaluation were matched. Box AP50 was averaged across the other three public real test sets, excluding source X. Generated-only bar values differ across X groups because each uses a different set of three test sources. TV5K, TopViewMouse5K. Bars show means of three seeds and dots show individual seeds. These comparisons measure transfer to other recording sources; no target-test data were used for training or selection. JAX denotes the Kumar laboratory open-field video resource.

**b,** Crop pose models initialized from YOLO11s-pose COCO weights, using the same MouseWorld-DET boxes and approximately 15,240 updates. Training conditions are real CalMS21 crops, real plus conventional augmentation, generated crops and generated plus real crops. Conventional augmentation includes polarity inversion, photometric changes and scale/translation. Correct-skeleton yield is reported at PCK@0.2. The real-only arm has one seed; the other arms have three seeds. CalMS21-B is a training-source reference for the real-data-containing arms, marked by colored hatching; its test recordings are held out. TV5K-A, TopViewMouse5K-A; DLC OF, DeepLabCut open field; SLEAP OF, SLEAP open field. All five evaluated groups are shown, including SLEAP open field.

### Supplementary Figure 5

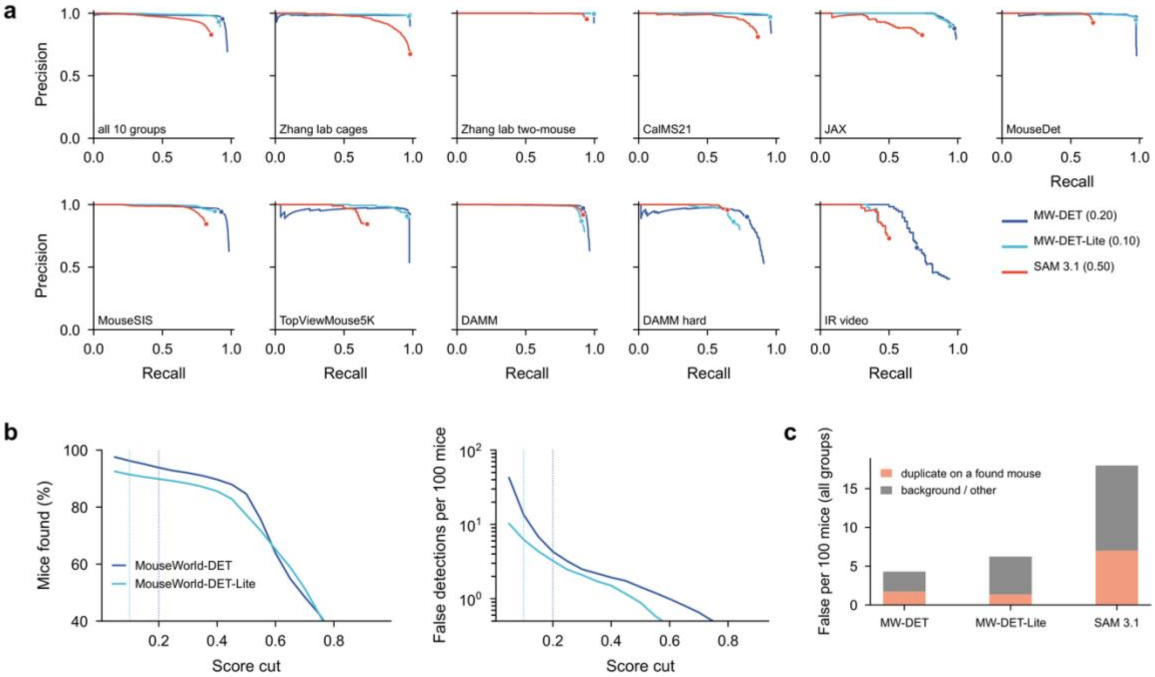


**Supplementary Figure 5. Detection performance across recording datasets.**

**a,** Precision–recall curves for all ten recording groups and individual groups. Curves span the available prediction-score range for each model. Dots indicate the reported operating thresholds. Matching uses one-to-one point-in-box assignment and is distinct from conventional box-IoU average precision.

**b,** Pooled threshold sensitivity for MouseWorld-DET and MouseWorld-DET-Lite. Dotted lines indicate the operating thresholds. SAM 3.1 is omitted from this threshold sweep because predictions below a score of 0.50 were not retained.

**c,** False detections divided into duplicate detections on an already-found mouse and background/other detections.

This supplementary analysis uses a separate reference annotation set (3,063 images; 7,663 mouse instances) from main **Fig. 3a–c** (8,022 instances). Model selection used validation data separate from the final test data (Methods).

### Supplementary Figure 6

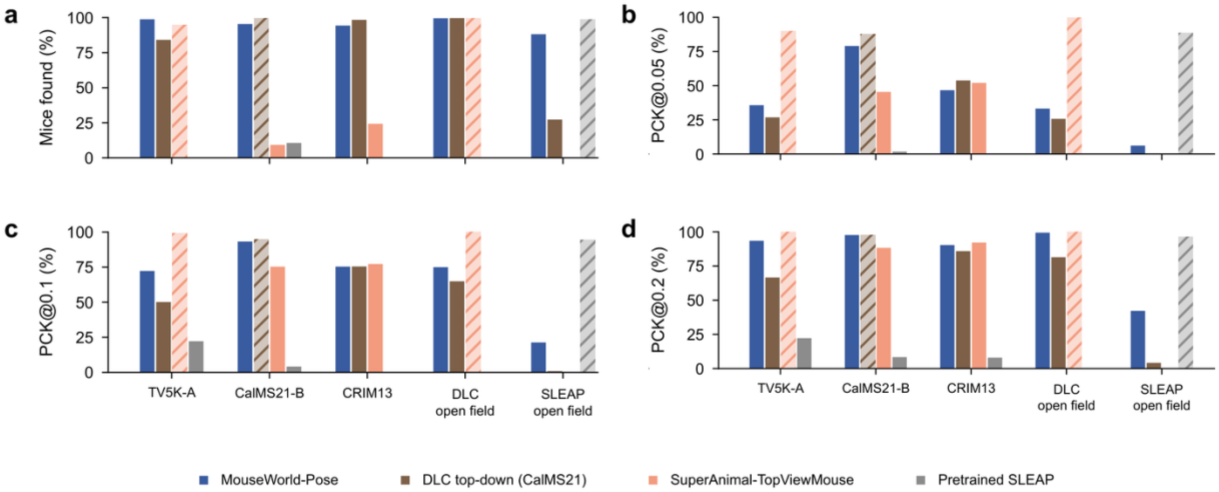


**Supplementary Figure 6. Detection and landmark localization across datasets.**

**a,** Reference mice found by each model on the same five displayed test sets.

**b–d,** PCK at thresholds 0.05, 0.1 and 0.2, respectively, among detected and matched mice; detection coverage is shown in a. Hatching identifies a comparison model’s own training source. Predictions are matched by linear assignment on center distance with a 0.5-body-length gate. Shared keypoints are the nose, ears, neck and tail base; ears are unordered. CalMS21-B keypoint references are MARS pose-estimator outputs rather than human annotations.

In contrast, correct-skeleton yield in **Fig. 4** uses all annotated mice, with missed mice counted as incorrect.

### Supplementary Figure 7

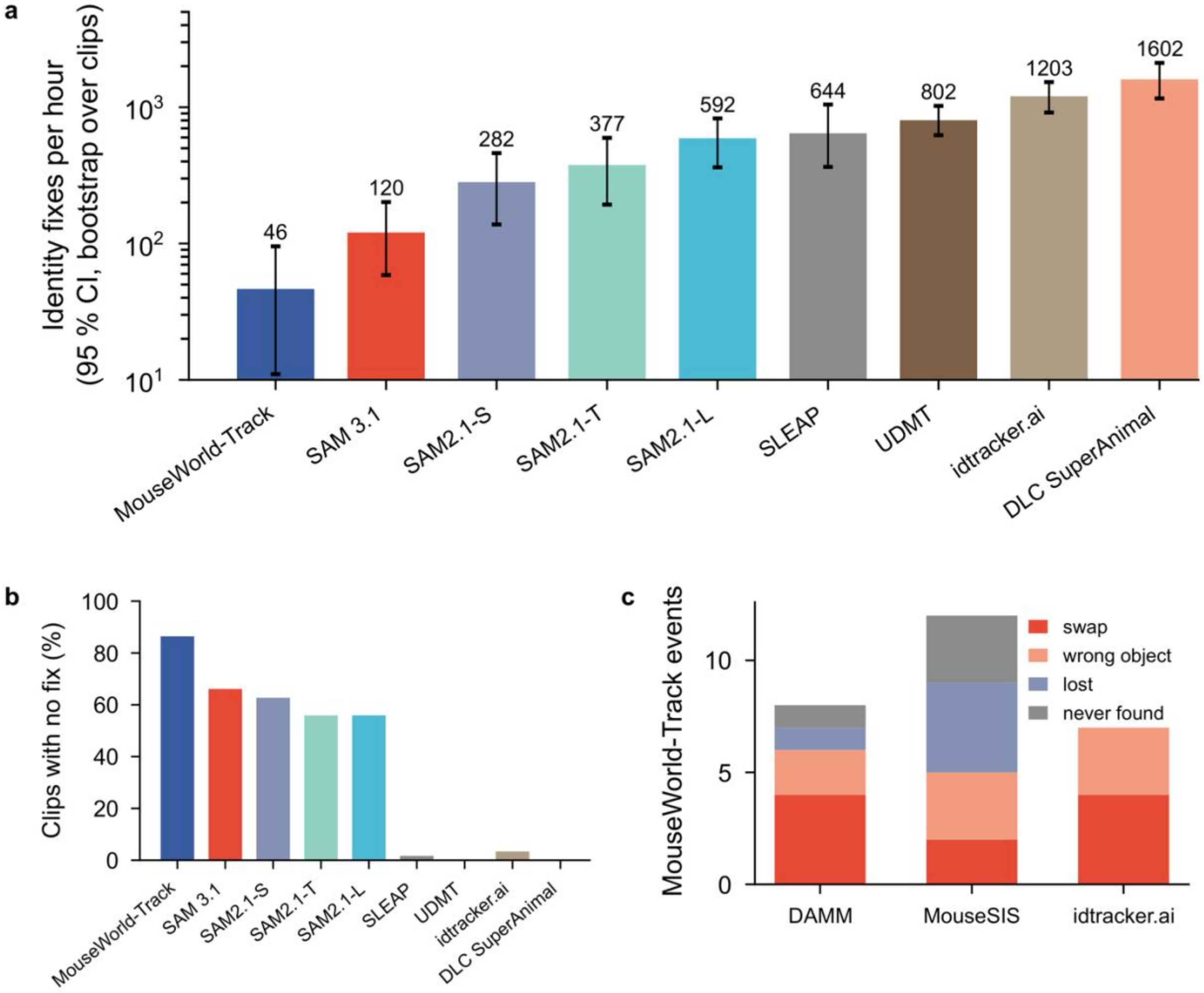


**Supplementary Figure 7. Tracking errors across recording clips.**

**a,** Pooled reference-derived identity fixes per hour with 95% intervals from 10,000 bootstrap resamples of clips. MouseWorld-Track was evaluated on 34.9 min across seven groups; UDMT had aligned results for a subset of clips. These are event counts, not measured human correction times.

**b,** Percentage of scored clips with no identity fix for each method.

**c,** All 27 MouseWorld-Track identity-fix events in evaluation data, grouped by dataset and error type. The scored Zhang-laboratory evaluation windows contain no events.

MouseWorld-Track and SAM 3.1 have overlapping bootstrap intervals. No formal paired superiority test is reported; the available-clip totals differ for UDMT.

### Supplementary Figure 8

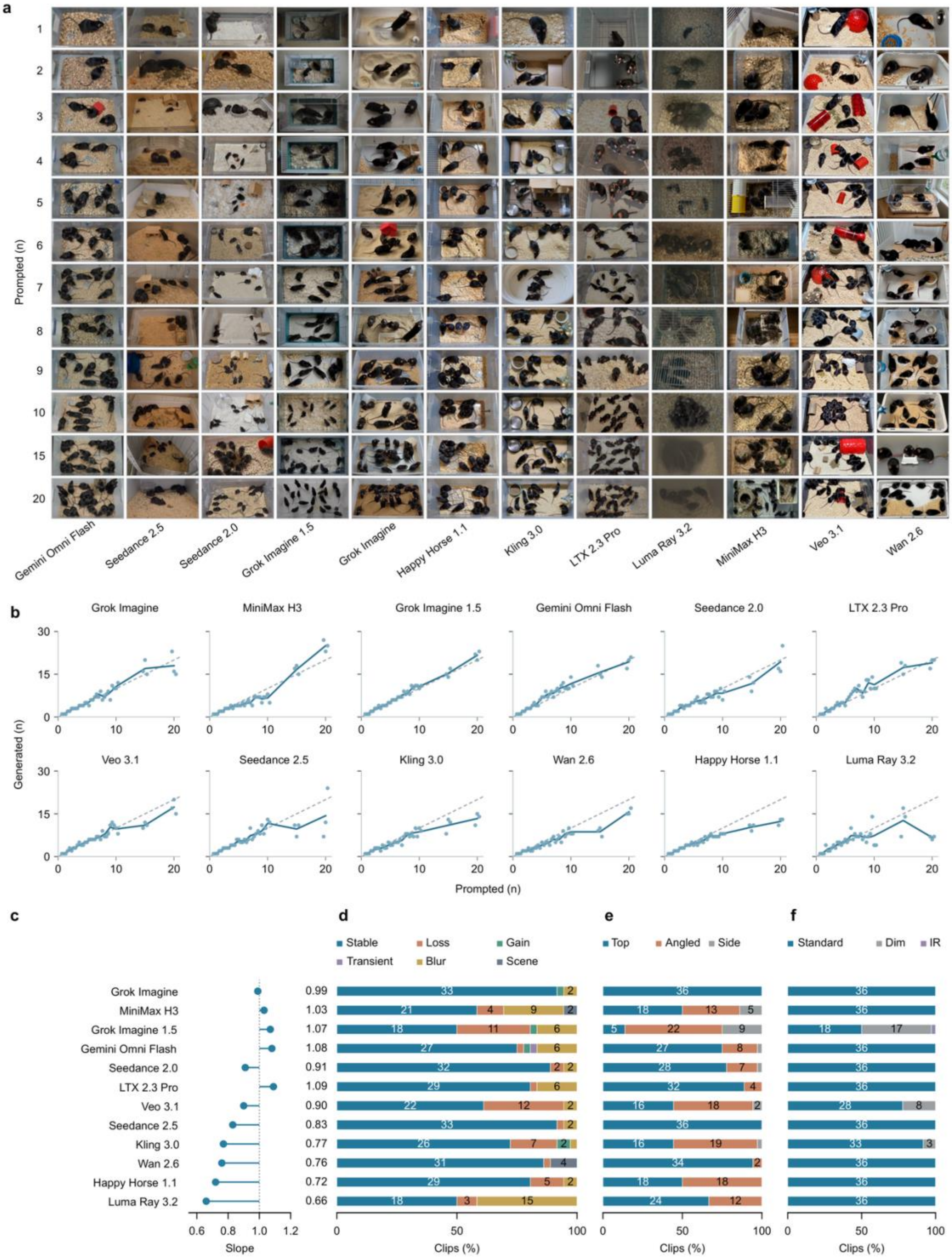

**Supplementary Figure 8. Count fidelity and visual consistency of generated videos.**

Twelve generators produced replicate clips for each requested count of 1–10, 15 and 20 mice. Prompts specified black mice in a home cage, a continuous top-view shot and ambient light. These benchmark clips were separate from the MouseWorld training collection.

a, Selected example frames for all 12 generators, with requested counts in rows and generators in columns. The grid contains 144 illustrative frames, one per generator and requested count; it does not display every replicate.

b, Generated versus requested mouse counts. Points show individual clips, solid lines connect the arithmetic mean at each requested count and dashed lines indicate equality. Horizontal offsets separate observations.

c, Least-squares count slopes fitted through the origin. A slope of 1 indicates aggregate agreement, rather than the fraction of clips containing exactly the requested number; overcounts and undercounts can offset one another.

d–f, Classifications of temporal continuity (d: stable, loss, gain, transient, blur and scene change), camera view (e: top, angled and side) and illumination (f: standard, dim and infrared, IR). The generator order is shared across c–f. Stacked-bar widths show percentages per generator; segment labels indicate category counts. Continuity classes describe animal-number stability, not persistent individual identity. Panels summarize descriptive outcomes.
